# Epistasis generates antigen-specific tradeoffs and reshapes accessible maturation paths in HIV-1 bnAbs

**DOI:** 10.64898/2026.12.09.772662

**Authors:** Jaansi R. Patel, Won-Gyeom Yang, Jumanah Manzary, Yishai Blum, Thomas Chan, Guo Chen, Jordan Chen, Sandro M. Colacito-Bobadilla, Madeline L. Day, Ibne A. Faruk, Kate L.-W. Hsia, Yuying Huang, Kay E. Hwang, Joy Jiang, Alp Karadogan, Minso Kim, Katherine E. Lam, Katherine K. Le, Andrew R. Levy, David L. Li, Erin X. Li, Yijar Lin, Safaa S. Mohammed, Seokhwan Moon, Maritella Petsa, Valentina Rubio Martinez, Ellis W. Schroeder, Cloris F. Shi, Satvika Singh, Doanh M. Vu, Leonard Walletzký, Grace E. Weathersby, Shelley M. Wei, Julia Wu, Kendall S. Wu, Sean Yu, Christina J. Yum, Shawn Z. Zhang, Kenneth B. Hsu, Emma Nagy, Andrew W. Murray, Alexandra J. Poret, Tatiana Ruiz-Bedoya, Michael M. Desai, Joao A. Ascensao

**Affiliations:** Harvard College, Harvard University, Cambridge, MA 02138; Department of Molecular and Cellular Biology, Harvard University, Cambridge, MA 02138; Graduate Program in Systems, Synthetic, and Quantitative Biology, Harvard University, Cambridge, MA 02138; Graduate Program in Biophysics, Harvard University, Cambridge, MA 02138; Department of Organismic and Evolutionary Biology, Harvard University, Cambridge, MA 02138; Department of Physics, Harvard University, Cambridge, MA 02138

**Keywords:** broadly neutralizing antibodies, affinity maturation, epistasis, binding-affinity landscapes, vaccine design

## Abstract

Eliciting broadly neutralizing antibodies (bnAbs) against HIV-1 requires guiding antibody lineages through somatic mutations that improve recognition of diverse viral variants. However, how interactions among mutations constrain affinity maturation and shape responses to different antigens remains poorly understood. Here we construct combinatorial binding-affinity landscapes for nine HIV-1 CD4-binding-site bnAbs, measuring the binding affinities of ~ 8,000 bnAb variants to two HIV Env variants. We find that the architecture of these landscapes varies substantially among antibodies, including among those that share a germline V gene and parallel somatic mutations. For example, in the VH1-46 antibodies CH235.12 and 1NC9, the CDRH2 substitutions S56R and T57P reshape the relationship between binding to two divergent antigens: in CH235.12, a S56R-dependent and antigen-specific tradeoff emerges only as other mature residues accumulate, whereas in 1NC9 the corresponding cost can be compensated by T57P and other CDRH2 substitutions. Simulating affinity maturation on these landscapes, we find that even epistatic interactions explaining little of the overall affinity variance can nonetheless substantially alter the accessible maturation trajectories, since maturation samples only a small, selection-biased region of sequence space. Our results indicate that antigen-specific tradeoffs can be properties of combinations of mutations rather than of individual substitutions, and that closely related bnAbs may require different elicitation strategies.

---

**H**uman immunodeficiency virus type 1 (HIV-1) poses a persistent challenge to vaccine development because it can rapidly acquire mutations that preserve viral function while enabling escape from the host immune response (1). Its extensive genetic and functional diversity further complicates the formation of protective immunity against circulating strains (2). Broadly neutralizing antibodies (bnAbs) can neutralize diverse, heterologous HIV-1 strains, but arise in only a minority of individuals during natural infection (3). Reliably eliciting these antibodies is therefore a central goal of HIV-1 vaccine design (4).

HIV-1 initiates entry into host cells through binding of its envelope (Env) glycoprotein to the CD4 receptor (5). Env is a trimer of gp120–gp41 heterodimers, with gp120 mediating CD4 binding. The requirement for this interaction constrains the CD4-binding site (CD4bs), making it an attractive vaccine target (6, 7). Only a small subset of infected individuals develop CD4bs-directed antibodies with broad heterologous neutralizing activity, which recognize the site through at least three structurally distinct modes. Two are germline restricted: IGHV1-2-derived VRC01-class bnAbs and IGHV1-46-derived 8ANC131-class bnAbs, both of which mimic CD4 through contacts involving heavy-chain complementarity-determining region 2 (CDRH2) (7–9). In contrast, CDRH3-dominated bnAbs derive from diverse germline genes and engage the CD4bs through a long, protruding heavy-chain complementarity-determining region 3 (CDRH3) (10). Germline-restricted bnAbs frequently acquire shared somatic mutations across independent lineages, potentially reflecting constraints imposed by both intrinsic mutational biases and the functional requirements for breadth (11–14).

Eliciting CD4bs-directed bnAbs by vaccination is challenging because these antibodies often emerge after years of antibody-virus coevolution and accumulate extensive somatic hypermutation (15, 16). A successful immunization regimen must recruit appropriate naive B-cell precursors through priming and then guide their affinity maturation through successive boosts (17, 18). Germline-targeting immunogens have recruited precursors of both IGHV1-2-derived (19, 20) and IGHV1-46-derived bnAbs (21). For example, the engineered immunogen eOD-GT8 60mer elicited VRC01-class responses in 97% of vaccine recipients in a phase 1 trial (22), and a germline-targeting immunogen primed IGHV1-46-restricted CH235-class precursors in nonhuman primates (21). Boosting immunogens have also been designed to select specific antibody mutations by exploiting B-cell maturation constraints (23) or through molecular-dynamics-guided Env redesign (24).

Selecting the appropriate mutations, however, also requires understanding how their effects depend on the order in which they arise. Epistasis, or the dependence of a mutation’s phenotypic effect on its genetic background, can make the same substitution beneficial in one intermediate and deleterious in another (25, 26). Sequential immunization may therefore need to establish permissive intermediates before selecting subsequent mutations (27, 28). Identifying these intermediates and the mutational paths connecting them is an important step toward designing regimens that guide bnAb maturation (23, 24, 29, 30). Yet the mutations required for breadth and potency and the order in which they can be productively acquired remain incompletely understood (14).

Here, we investigate how genetic background and antigen identity shape the binding-affinity landscapes underlying CD4bs-directed bnAb maturation. Building on combinatorial approaches that systematically revert somatic mutations to their inferred germline residues (31, 32), we constructed libraries spanning all possible combinations of ten selected heavy-chain substitutions in each of nine bnAbs. We used Tite-seq to measure binding of each antibody sequence variant to two model HIV-1 gp120 antigens, a clade B (SF162) and clade C (CH505TF) variant, and combined these measurements with epistatic modeling and simulations of mutation acquisition to assess the accessibility of maturation trajectories within the sampled sequence spaces. We find that across these landscapes, additive contributions to affinity coexist with specific, strongly background-dependent interactions whose effects can differ between antigens and between antibodies of the same germline-defined class. These findings identify context-dependent constraints on bnAb maturation and provide a framework for finding target evolutionary pathways that could be elicited by sequential immunization. Interactive visualizations of the data presented in this paper can be found at desai-lab.com/hiv-bnabs/.

## Results

### Binding Affinity Landscape of HIV Antibodies

This work was performed as part of the laboratory section of the Harvard University undergraduate course LS50: Integrated Science. Students were assigned to groups, where each group designed and constructed a combinatorial HIV-1 bnAb library in the Fall semester, and subsequently analyzed the resulting binding data in the Spring semester. Of the fifteen original bnAb libraries, six failed during assembly; we were then left with nine bnAb libraries (6, 10–12, 36–40). For compactness, we refer to VRC07-523-F54.v3 as VRC07 and 44-VRC13.01 as VRC13 throughout the manuscript; the F54 mutation is the only engineered (i.e. not naturally occurring) mutation among the ten varied sites in any of these libraries. The combinatorial libraries were constructed by varying ten selected sites in each heavy-chain variable region between their inferred germline and mature amino acid identities (Figure 1A). Each library could therefore be composed of up to 2^10^ = 1024 possible genotypes. We restricted somatic substitutions to those that were each a single nucleotide substitution from the inferred germline codon. For the VH1-2- and VH1-46-class antibodies, whose paratopes are dominated by CDRH2, we included all eligible substitutions in the CDRH2 loop. We selected the remaining sites to sample mutations distributed across the linear sequence and three-dimensional structure (10). For the CDRH3-dominated antibodies, selected sites were distributed across the variable region (Figure 1B, Figure S1). Throughout these analyses, germline and mature states refer to the identities at the ten selected sites; the libraries do not span all somatic mutations in each antibody.

**Fig. 1.**
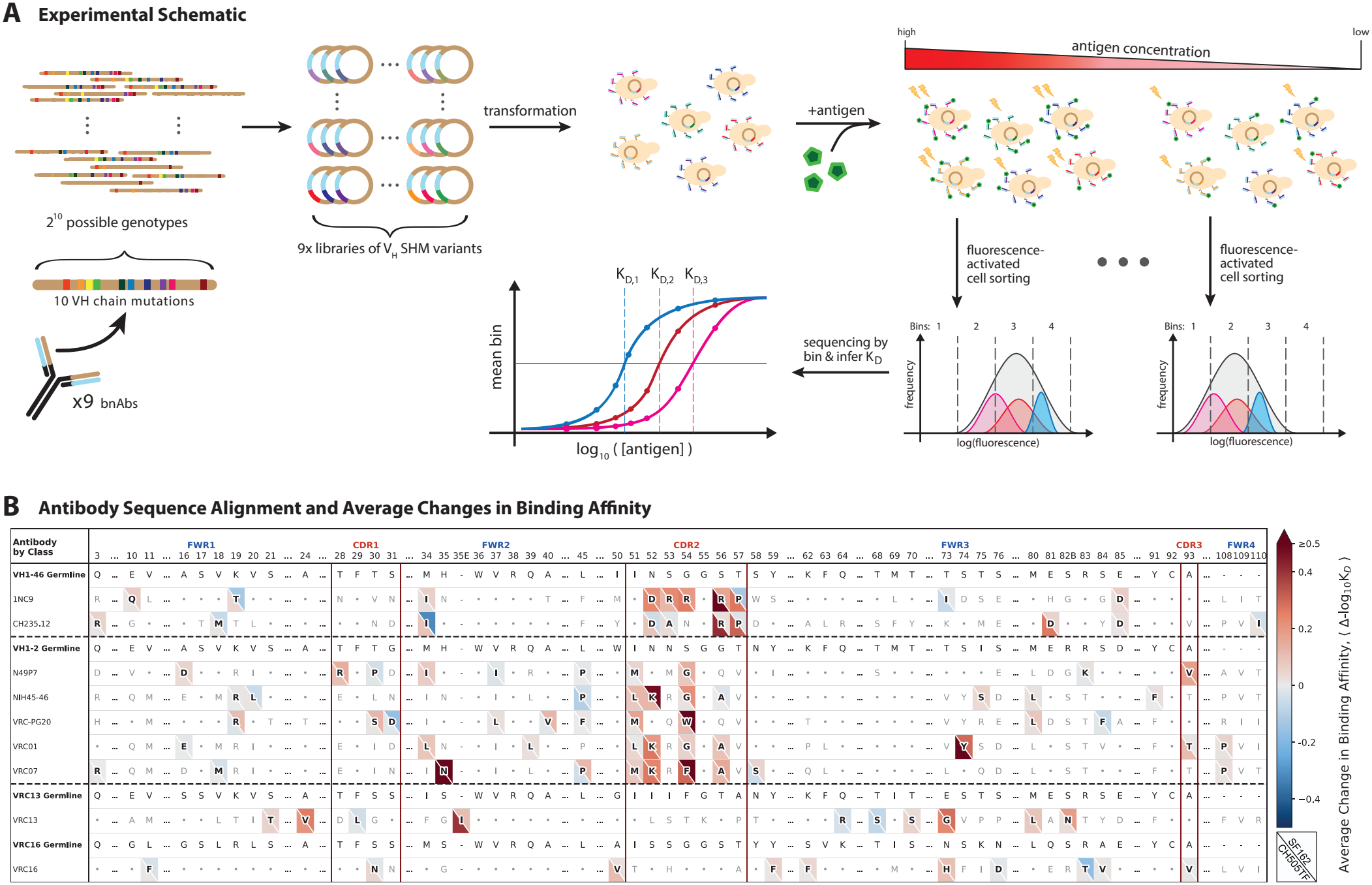
Experimental design, sequence alignments, and average changes by mutation. **(A)** Workflow of the Tite-seq assay. For each bnAb library, ten amino acid residues from the heavy chain variable region were selected to form a combinatorial library of heavy chain variants with each variant paired to a unique barcode sequence. Barcoded scFv libraries were transformed into yeast for surface display. The libraries were titrated with varying concentrations of fluorescence-labeled antigens and sorted into four bins by antigen fluorescence via FACS. The relative proportion of each barcode in each bin was determined by high-throughput sequencing. Dissociation constants (K_D_) were inferred from the change in mean bin fluorescence across antigen concentrations. **(B)** Sequence alignment and average change in binding affinity of amino acid residues in the nine libraries. Using the Kabat numbering scheme (33, 34), the table displays sections of the heavy chain variable that were part of any of the libraries at least once. Parts of the variable region not shown are indicated by “…” signs. We also show the inferred germline V gene sequence of each antibody class (individual bnAbs in the case of CDR H3-dominated bnAbs) for reference. Each of the ten selected residues in a given bnAb library are shown in boxes that are shaded by the average change in binding affinity upon acquisition of the mutation. The top right triangle represents change in binding affinity to SF162; the bottom left triangle to CH505TF. CDR and FWR boundaries were determined by the IMGT scheme (35).

We measured binding affinity using Tite-seq, which combines yeast surface display, flow cytometry, and high-throughput sequencing to infer equilibrium dissociation constants (*K*_*D*_) for individual bnAb variants (Figure 1A) (31, 41). Each library was assayed against two full-length monomeric gp120 antigens from isolates that differ in clade and neutralization sensitivity: SF162, a clade B tier-1 isolate, and CH505TF, a clade C tier-2 transmitted/founder isolate (42). We use monomeric gp120 instead of Env trimers to avoid avidity artifacts, consistent with related recent work involving yeast display of HIV bnAbs (43). For simplicity, we refer to the monomeric gp120 preparations as simply SF162 and CH505TF, and we write {*bnAb*}–{*antigen*} to refer to a given bnAb library assayed for binding affinity against a given antigen. Notably, one of the bnAbs that we studied, CH235.12, was isolated from the individual infected with CH505TF. Affinities weaker than the detection limit were pinned to the assay detection limit (*K*_*D*_ = 10^−6^ M for both antigens) and treated as censored in subsequent modeling. We obtained affinity estimates for an average of 894 of the 1024 possible genotypes per library. Across libraries, −log_10_ *K*_*D*_ estimates from two independent biological replicates showed a median Pearson correlation of 0.88 (range 0.72–0.96; Figure S2). Here and below, *K*_*D*_ is expressed in molar units, so larger values of −log_10_ *K*_*D*_ indicate tighter binding.

To summarize mutational effects across each library, we calculated the background-averaged effect (44) of replacing each inferred germline residue with its mature counterpart (Figure 1B). This effect is the mean difference in −log_10_ *K*_*D*_ between pairs of measured genotypes that differ only at the focal site. Effects varied widely, and the same substitution was observed to have markedly different average effects in different antibody backgrounds. Some substitutions, such as A16E in VRC01, had average effects close to zero. Most shifted affinity for both antigens in the same direction, whereas others, such as M34I in CH235.12 and T57P in 1NC9, had opposing antigen-specific background-averaged effects (Figure S1). Substitutions such as L45P in NIH45-46 and T68S in VRC13 reduced affinity for both antigens, on average. These substitutions may have hitchhiked with beneficial mutations during lineage evolution or conferred benefits against antigens outside the panel examined here.

In the VH1-2-restricted and VH1-46-restricted libraries, CDRH2 substitutions generally had the largest background-averaged effects, although some sites outside CDRH2 had comparable effects. For example, H35N in framework region 2 (FWR2) of VRC07 increased −log_10_ *K*_*D*_ by approximately 0.5 for both antigens (*p <* 0.001 for each), exceeding the effects of most individual CDRH2 substitutions in this dataset.

Affinity generally increased with the number of mature-state residues in each bnAb library, with parallel gains in binding to the two antigens (Figure 2). However, CH235.12 showed a different pattern: increasing numbers of mature-state residues were associated with improved CH505TF binding but reduced SF162 binding. NIH45-46, VRC-PG20 and VRC16 displayed weak binding, especially to CH505TF. VRC-PG20 binding to SF162 shows strong bimodality; this can be explained by a single substitution with an extremely strong first-order effect, S54W, where the weaker binders all have the germline allele, whereas the stronger binders all have the mature allele (Figure S20). Among the genotypes with all ten sites in the mature state, all antibodies except CH235.12 and 1NC9 bound SF162 more tightly than CH505TF (Figure 2); both exceptions were VH1-46-derived.

**Fig. 2.**
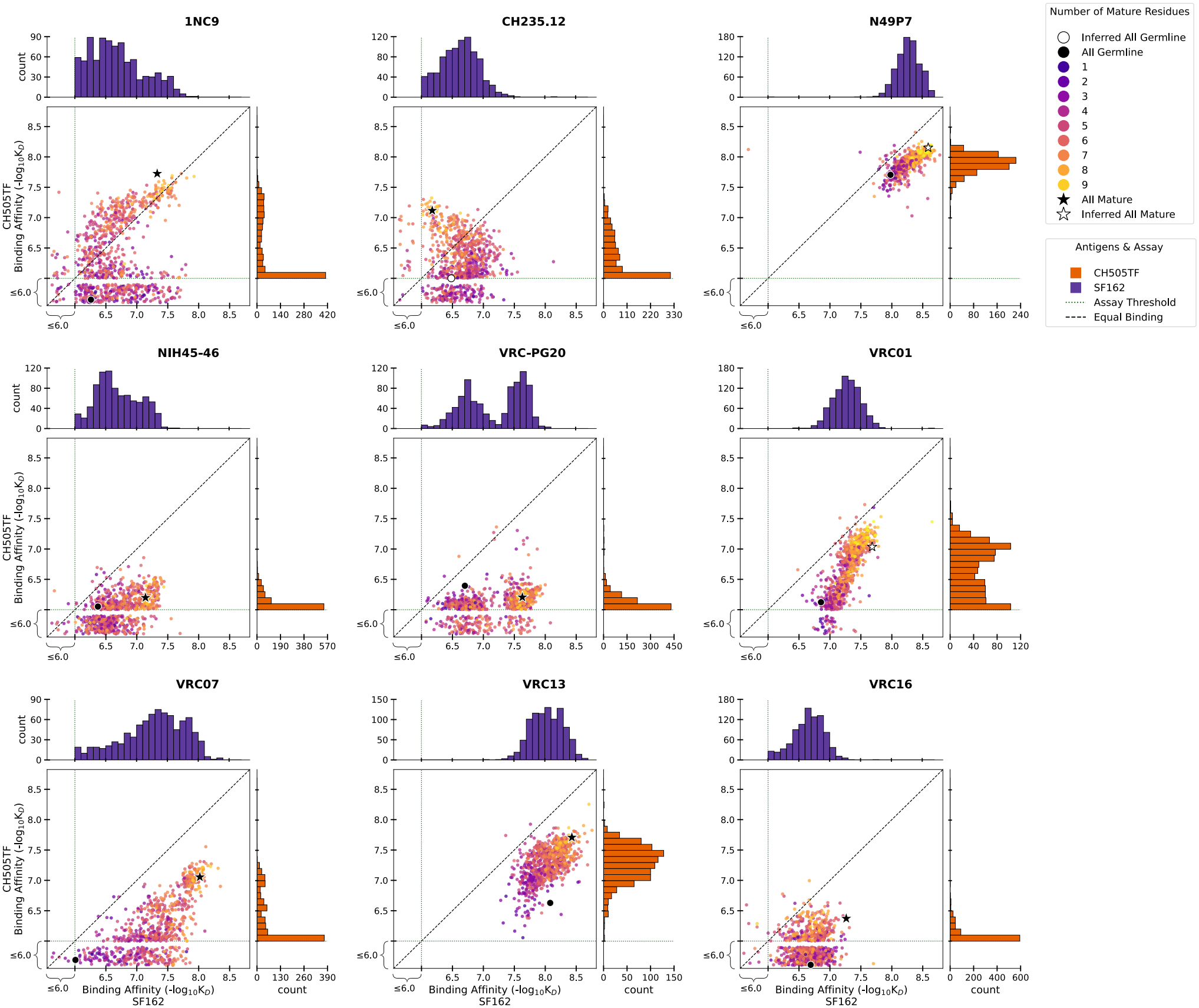
Distribution of binding affinities in each library for each antigen. Scatter plots show the binding affinities of individual genotypes for SF162 (x-axis) and CH505TF (y-axis), with marginal affinity distributions shown above and to the right of each plot, respectively. Affinities are expressed as −log_10_ *K*_*D*_, with *K*_*D*_ in molar units. Genotypes with measurements for only one antigen are excluded. Points are colored by the number of mature-state residues, with the fully germline and fully mature genotypes indicated by a filled circle and a star, respectively. When experimental measurements are unavailable for these genotypes, affinities predicted by the best-fit censored regression model are shown as open circles and open stars, respectively. Points at the assay detection limit (−log_10_ *K*_*D*_= 6) are randomly jittered below the threshold line for visibility.

### Epistatic architecture varies across antibody-antigen landscapes

To characterize the dependence of mutational effects on genetic background, we fit a truncated, reference-based model of epistasis (44–46) to each antibody–antigen landscape:

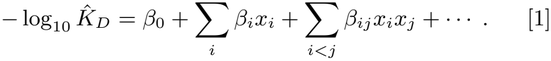

Here, *x*_*i*_ ∈ {0, 1} denotes the state of site *i*, with 0 and 1 corresponding to the inferred germline and mature residues, respectively. The intercept *β*_0_ is the predicted phenotype of the reference genotype, in which all ten selected sites are in the germline state. Each *β*_*i*_ describes the effect of a single substitution in this reference background, and each *β*_*ij*_ describes the pairwise departure from additivity, with higher-order terms capturing interactions among additional sites. Because we expect log_10_ *K*_*D*_ ∝Δ*G*, if two or more sites have energetically independent effects on binding affinity, their corresponding epistatic terms should be zero (47, 48). We fit the models using censoring-aware elastic-net regression (49, 50) and selected the maximum interaction order and regularization parameters by leave-one-group-out (LOGO) cross-validation, holding out all replicate measurements of a genotype together (Supplementary Methods, “Reference-based epistatic model”). We excluded VRC16, NIH45-46, and VRC-PG20 from this analysis because of poor model fits associated with extensive censoring (Figure S3) and site-dependent prediction errors (Figure S4), leaving six antibodies for analysis.

The fitted coefficients revealed pronounced differences between antibody classes and between antigens (Figure 3A). The two VH1-46-class antibodies showed large coefficients across the retained interaction orders, with strong antigen dependence. Their strongest interactions involved CDRH2 residues; in particular, the S56R*×*T57P interaction was prominent in both 1NC9 and CH235.12. Pairwise interaction signs also differed strongly between antigens. For example, interactions between sites 56, 57, and 81 in CH235.12 were strongly synergistic for CH505TF binding but antagonistic for SF162 binding.

**Fig. 3.**
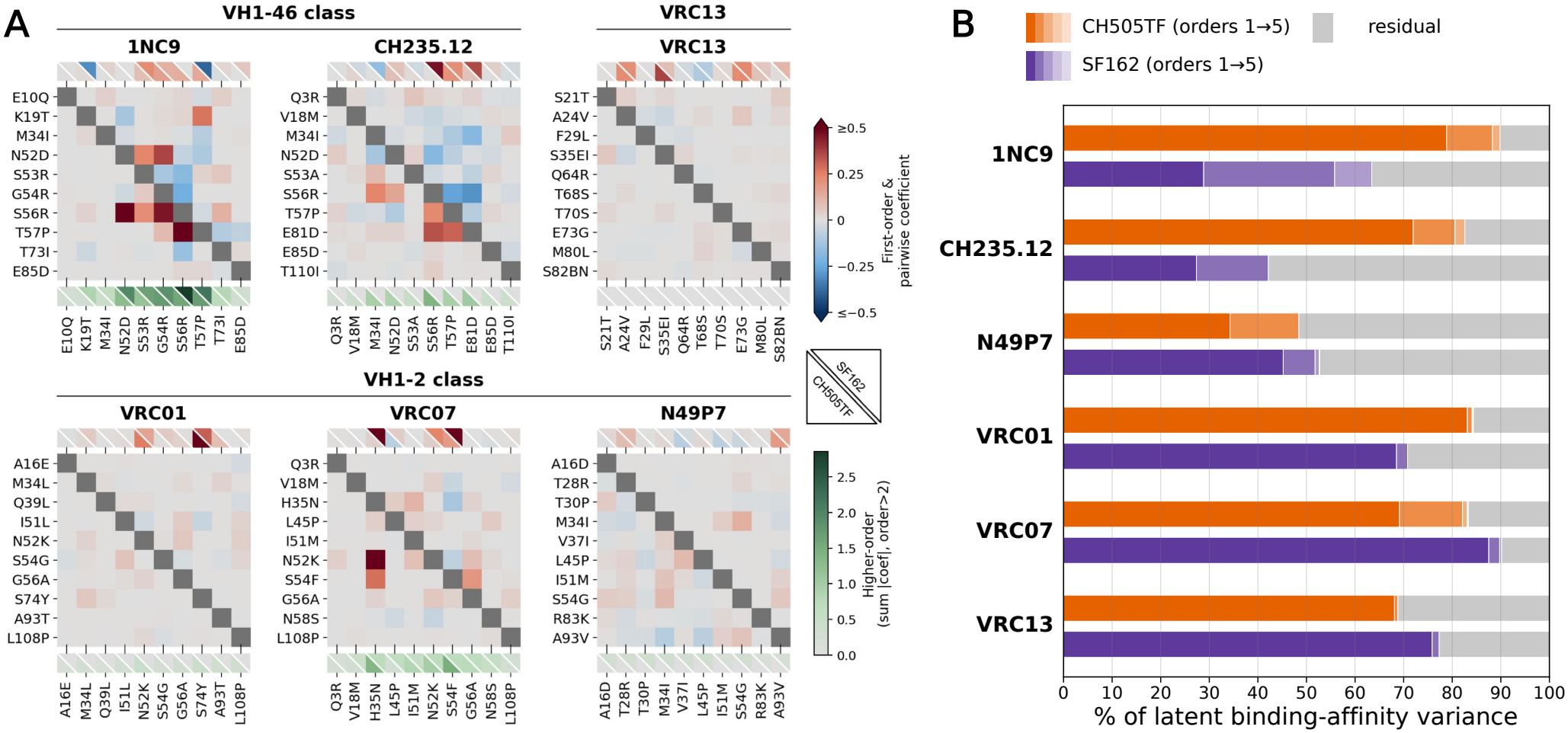
Epistatic landscape of CD4bs bnAb affinity across genotype classes. (**A**) Heatmaps of first-order, pairwise, and higher-order (order *>* 2) coefficients from the fitted censored regression models for the ten selected mutation sites. From top to bottom, we show the first-order coefficients for each mutation, then the second-order coefficients for each pair of mutations, and then a summary of contributions of each mutation to higher-order coefficients. Higher-order contributions are summarized as the sum of absolute coefficient magnitudes (Σ|coefficient|). First-order and higher-order cells are divided by antigen, whereas pairwise coefficients are shown in the upper (SF162) and lower (CH505TF) triangles of each matrix, with diagonal cells masked in gray. Colors indicate coefficient values. The color scale for first- and second-order coefficients is clipped at *±*0.5 (maximum observed absolute coefficient: 0.80). (**B**) Fraction of binding-affinity variance explained by additive (first-order) through fifth-order mutational interactions, decomposed by interaction order in the Walsh–Hadamard basis for each antibody with a successfully fitted epistatic regression model, accounting for the effects of censoring. Within each bar, shading progresses from darkest (first order) to lightest (fifth order). Missing segments indicate interaction orders that were either absent from the selected model or contributed no additional explained variance.

VRC13 and the retained VH1-2-class antibodies generally showed strong additive contributions but weaker, more diffuse epistatic interactions. In VRC01, the largest additive effects were associated with N52K and S74Y; in VRC07, they were associated with H35N, N52K, and S54F. Despite this overall pattern, two CH505TF-specific interactions in VRC07, H35N × N52K and H35N × S54F, were the strongest pairwise interactions among the retained VH1-2-class antibodies. N49P7 had small coefficients at all orders, consistent with the limited affinity changes observed upon reverting all ten selected sites to their inferred germline identities.

We next examined whether coefficient magnitudes were associated with structural proximity (Figure S5; Supplementary Methods, “Structural analysis”). First-order coefficient magnitudes often decreased with increasing distance from the antigen, although no correlation remained significant after multiple-testing correction. Associations between pairwise coefficient magnitude and inter-residue distance were generally weaker– for example, the prominent H35N × N52K and H35N × S54F interactions in VRC07–CH505TF involved residues that were not close in the reference structure. Spatial proximity alone therefore did not account for the strongest pairwise interactions, a result consistent with long-range functional coupling between spatially separated residues, though this structural analysis alone does not establish its molecular mechanism.

To quantify the contributions of different interaction orders, we transformed each fitted landscape into the Walsh– Hadamard basis (44, 51) and evaluated the variance in measured −log_10_ *K*_*D*_ explained by successive order-truncated predictions, accounting for the effects of censoring (Figure 3B; Supplementary Methods, “Variance partitioning by interaction order”). The full models explained between approximately 40% of the variance in the CH235.12–SF162 measurements and up to approximately 90% for 1NC9–CH505TF. Unexplained variance may reflect measurement noise, interactions not captured by the fitted models, and limitations associated with incomplete genotype sampling and censoring. Additive terms accounted for most of the explained variance in most landscapes, especially in VRC07–SF162 and VRC01–CH505TF. Epistatic terms made larger relative contributions in the 1NC9–SF162 and CH235.12–SF162 landscapes than in the corresponding CH505TF landscapes. Thus, antigen identity altered the balance between additive and epistatic contributions even within a single antibody library.

The two VH1-46-derived antibodies, CH235.12 and 1NC9, showed extensive, antigen-dependent epistasis; we now turn our attention to understanding their landscapes in greater detail.

### S56R conditions an antigen-specific affinity tradeoff in CH235.12

Upon inspection of the fit epistatic coefficients, S56R and T57P emerged as key candidate mutations that strongly modulate the binding affinity landscape in antibodies CH235.12 and 1NC9. Stratifying the 877 genotypes measured against both antigens by their identities at sites 56 and 57 revealed distinct binding patterns (Figure 4A,C). When both sites retained their inferred germline residues, CH505TF affinity remained near the assay detection limit, whereas SF162 affinity spanned a broader range. T57P alone produced little change in this pattern. In contrast, genotypes carrying S56R exhibited a negative association between affinities for the two antigens, which became stronger in the presence of T57P (*r* = −0.34 without T57P and *r* = −0.61 with T57P). Thus, while the tradeoff was indeed observed with S56R alone, it was notably accentuated by T57P. However, backgrounds lacking S56R were highly censored, limiting our ability to resolve potential differences in CH505TF affinity within this subset.

**Fig. 4.**
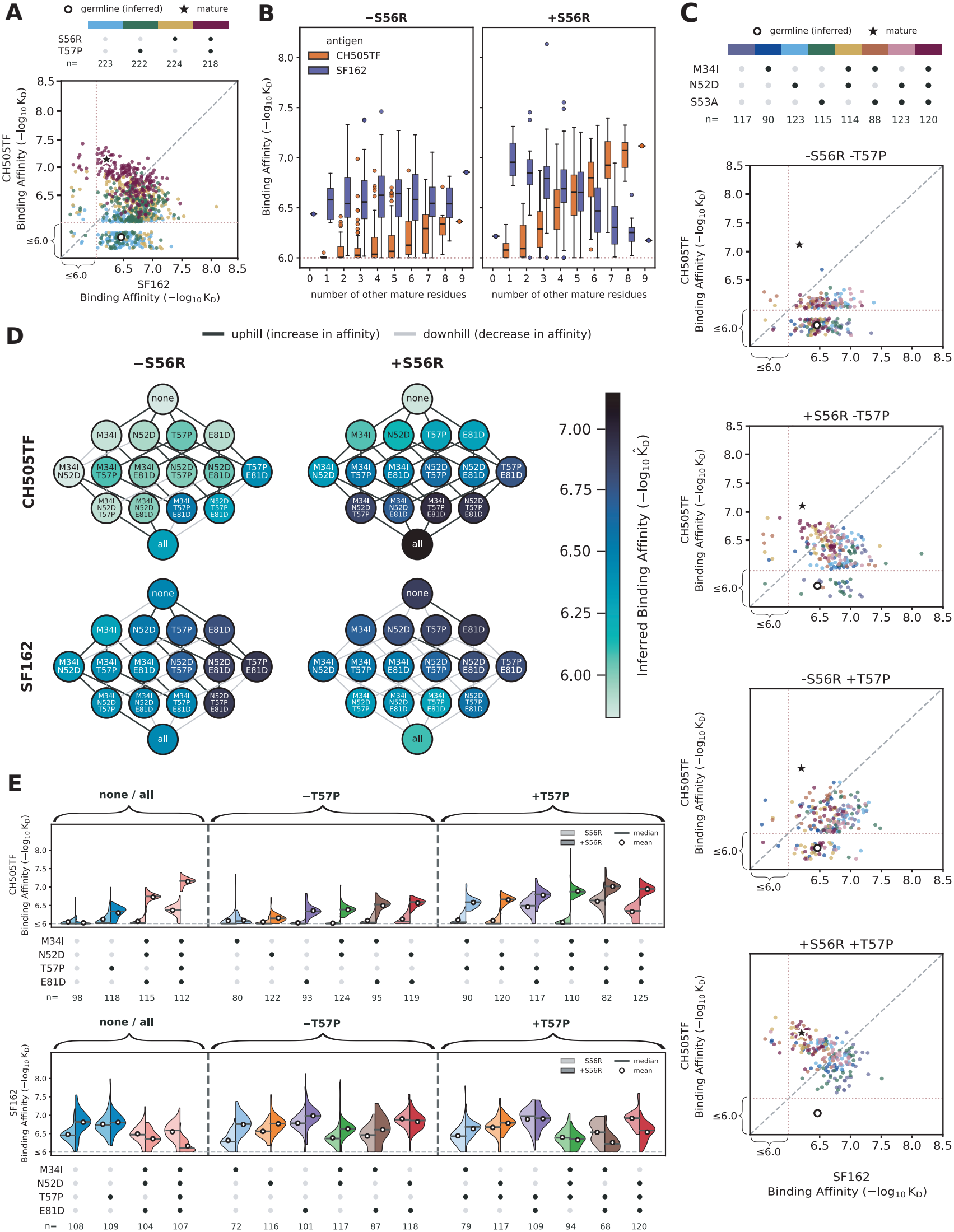
S56R-dependent interactions shape the tradeoff between CH505TF and SF162 binding in CH235.12. **(A)** Binding affinities for the 877 CH235.12 genotypes measured against both antigens. Replicate-averaged affinities are plotted for CH505TF (vertical axis) and SF162 (horizontal axis), with colors indicating the presence or absence of S56R and T57P. Affinities are expressed as −log_10_ *K*_*D*_, with *K*_*D*_ in molar units. **(B)** Binding affinity as a function of the number of mature-state residues at the nine selected sites other than position 56. Box plots show distributions for CH505TF (orange) and SF162 (purple), separately for genotypes lacking S56R (left) or carrying S56R (right). **(C)** Binding affinities stratified by the presence or absence of S56R and T57P. Points show replicate-averaged affinities for individual genotypes, colored by the combination of M34I, N52D, and S53A present. **(D)** Model-inferred affinity sub-landscapes over combinations of M34I, N52D, T57P, and E81D, shown separately for each antigen and for backgrounds with or without S56R. Nodes represent genotypes and are colored by predicted binding affinity. Edges connect genotypes differing by the acquisition of one focal substitution; dark and light edges indicate increases and decreases in predicted affinity, respectively. **(E)** Background dependence of the S56R effect. Paired violin plots show affinity distributions for genotypes with and without S56R (lighter and darker violins, respectively) across combinations of M34I, N52D, T57P, and E81D, pooling variation at the remaining sites. CH505TF and SF162 affinities are shown in the top and bottom rows, respectively. Within each row, the first group shows four reference combinations: none of the four focal substitutions, T57P alone, all three other focal substitutions without T57P, and all four substitutions. The second and third groups show the remaining combinations without and with T57P, respectively. Matching colors identify backgrounds with the same states at M34I, N52D, and E81D, allowing comparison across T57P states.

The dependence of the tradeoff on S56R was also evident in the relationship between antigen-specific affinity and the number of mature-state residues (Figures 4B, S6). Without S56R, additional substitutions were associated with little detectable change, on average, in affinity for either antigen. With S56R, affinity increased for CH505TF but decreased for SF162 as mature-state residues accumulated at the remaining sites. M34I, N52D, and S53A contributed prominently to this pattern (Figure 4C). In backgrounds carrying both S56R and T57P, accumulation of these substitutions shifted binding toward CH505TF and away from SF162. When sites 56 and 57 remained in the germline state, the same substitutions produced little detectable improvement in CH505TF binding and only a modest decline in SF162 binding.

The model-inferred sub-landscapes over M34I, N52D, T57P, and E81D showed how S56R altered the affinity changes associated with individual mutational steps (Figure 4D). Without S56R, predicted CH505TF affinity remained low across these combinations, while several substitutions or combinations improved SF162 binding. With S56R, the same sequence space instead showed predominantly increasing affinity for CH505TF and decreasing affinity for SF162 as substitutions accumulated. S56R therefore changed the consequences of acquiring these mutations, making steps toward stronger autologous binding increasingly costly for heterologous binding.

Conversely, the effect of S56R itself depended on which of these four substitutions were present (Figure 4E). Comparisons between genotypes with and without S56R, grouped by their identities at the four focal sites and pooling variation elsewhere, showed that S56R generally improved CH505TF affinity. The effect of S56R was negligible, however, when all four focal sites retained their germline identities. For SF162, S56R was beneficial in backgrounds carrying a single focal substitution, but its benefit diminished or reversed in more substituted backgrounds, consistent with sign epistasis in its background-averaged effect (25). Together, these results show that S56R does not impose a fixed cost on SF162 binding. Rather, its interactions with other mature-state residues establish a conditional tradeoff that increasingly favors CH505TF over SF162 within the sampled sequence space.

### T57P-dependent compensation of an S56R-associated affinity tradeoff in 1NC9

We next asked what behavior S56R and T57P produce in 1NC9, the other VH1-46 bnAb in our set of libraries. The joint affinity distribution of 1NC9 demonstrates the ability to develop strong binding to both CH505TF and SF162, as seen with the binding affinities of its fully mature variant, unlike the clearer tradeoff in the distribution of CH235.12. We see two distinct branches in the joint affinity distribution: one branch extends along the SF162 axis, with CH505TF affinity remaining near the assay detection limit, and another follows the diagonal, where affinities for both antigens increase together (Figure 5A). Genotypes lacking both S56R and T57P predominantly occupied the SF162-directed branch, while those carrying both substitutions populated the diagonal branch. While we observed a distinctive anti-correlation in affinity between the two antigens in S56R-containing backgrounds in CH235.12 (Figure 4A-C), the presence of S56R results in concurrent affinity gains to both antigens as mutations accumulate in 1NC9 (Figure 5B). To understand how other mutations might shape the affinity distribution, we further stratified genotypes by the CDRH2 substitutions N52D, S53R, and G54R (Figure 5C). In the absence of S56R and T57P, the accumulation of these substitutions improved SF162 affinity with little detectable improvement in CH505TF affinity. When both S56R and T57P were present, accumulation of the same substitutions supported gains against both antigens.

**Fig. 5.**
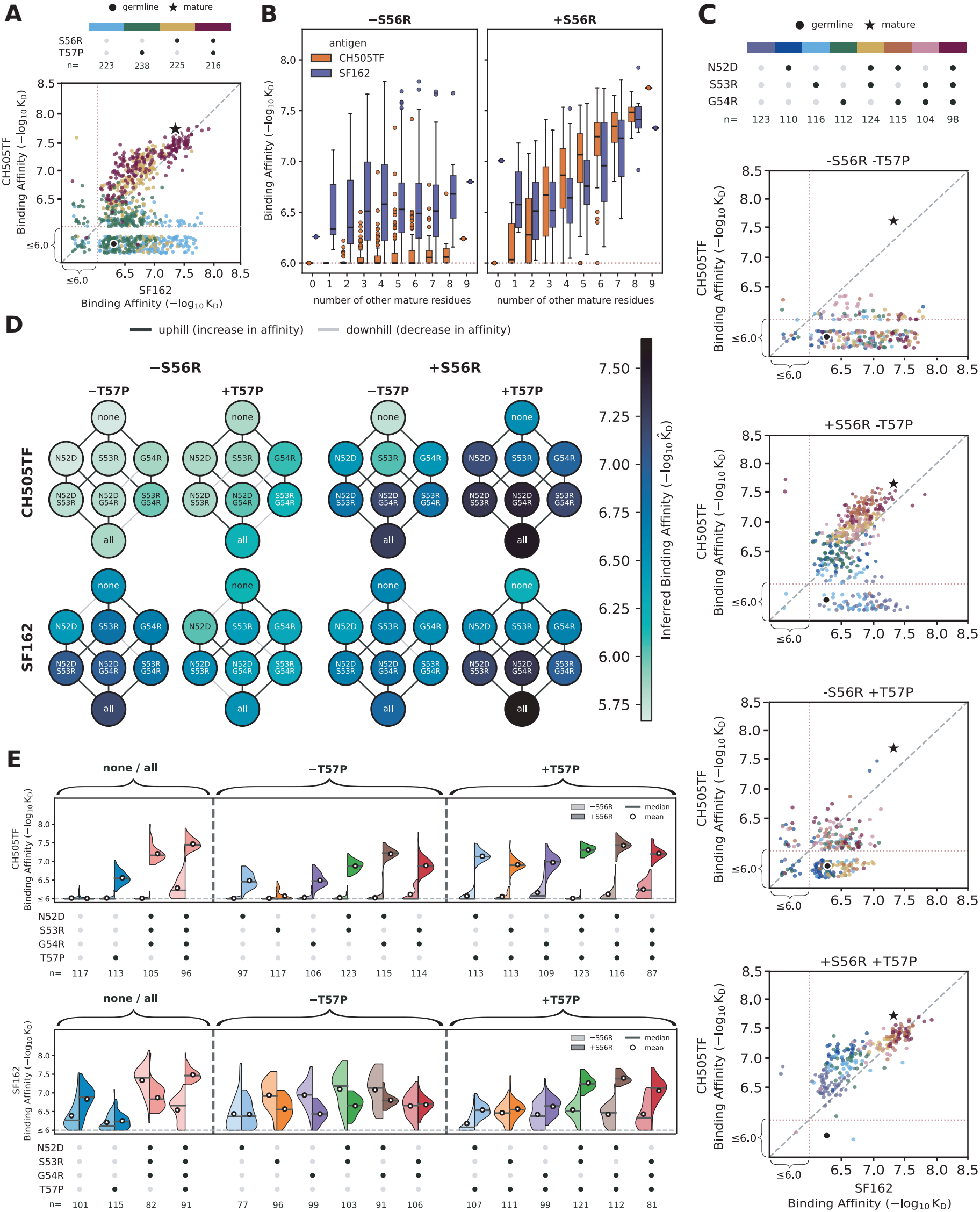
T57P-dependent interactions compensate an S56R-associated cost in 1NC9. **(A)** Binding affinities for 1NC9 genotypes measured against both antigens. Replicate-averaged affinities are plotted for CH505TF (vertical axis) and SF162 (horizontal axis), with colors indicating the presence or absence of S56R and T57P. Affinities are expressed as −log_10_ *K*_*D*_, with *K*_*D*_ in molar units. **(B)** Binding affinity as a function of the number of mature-state residues at the nine selected sites other than position 56. Box plots show distributions for CH505TF (orange) and SF162 (purple), separately for genotypes lacking S56R (left) or carrying S56R (right). **(C)** Binding affinities stratified by the presence or absence of S56R and T57P. Points show replicate-averaged affinities for individual genotypes, colored by the combination of N52D, S53R, and G54R present. **(D)** Model-inferred affinity sub-landscapes over combinations of N52D, S53R, and G54R, stratified by the four possible states of S56R and T57P. CH505TF and SF162 landscapes are shown in the top and bottom rows, respectively. Nodes represent genotypes and are colored by predicted binding affinity. Edges connect genotypes differing by the acquisition of one focal substitution; dark and light edges indicate increases and decreases in predicted affinity, respectively. **(E)** Background dependence of the S56R effect. Paired violin plots show affinity distributions for genotypes with and without S56R across combinations of N52D, S53R, G54R, and T57P, pooling variation at the remaining sites. CH505TF and SF162 affinities are shown in the top and bottom rows, respectively. Within each row, the first group shows four reference combinations: none of the four focal substitutions, T57P alone, all three other focal substitutions without T57P, and all four substitutions. The second and third groups show the remaining combinations without and with T57P, respectively. Matching colors identify backgrounds with the same states at N52D, S53R, and G54R, allowing comparison across T57P states.

The four model-inferred sub-landscapes over N52D, S53R, and G54R clarify the distinct contributions of S56R and T57P (Figure 5D). With both positions in the germline state, acquisition of the other CDRH2 substitutions primarily improved SF162 binding, while predicted CH505TF affinity remained near the detection floor. In backgrounds lacking T57P, S56R enabled substantial CH505TF gains but reduced SF162 affinity relative to corresponding backgrounds lacking S56R. In backgrounds lacking S56R, T57P produced only modest CH505TF gains and did not reproduce the landscape observed with both substitutions present. With both S56R and T57P, however, accumulation of N52D, S53R, and G54R improved binding to both antigens. This compensation depended on the surrounding CDRH2 sequence: S56R and T57P together initially reduced SF162 affinity when the other three sites retained their germline identities, but acquisition of those substitutions restored, and ultimately exceeded, the baseline affinity of SF162. The framework substitution K19T also modulated the combined effect of S56R and T57P on SF162 binding: this double substitution was generally slightly deleterious without K19T, but beneficial in its presence (Figure S8).

Comparisons across focal backgrounds showed how T57P altered the effect of S56R (Figure 5E). We grouped genotypes by their identities at N52D, S53R, G54R, and T57P, pooling variation at the remaining sites. S56R generally improved CH505TF affinity across nearly all backgrounds, but it only improved SF162 affinity when combined with T57P, consistent with sign epistasis (25). Both of these effects became more pronounced with more CDRH2 substitutions at the other identified sites. Thus, T57P changed whether acquiring S56R imposed a cost on SF162 binding or improved binding to both antigens.

This cost of acquiring S56R is distinct from the effects of subsequent mutations. Without T57P, introducing S56R generally improved CH505TF binding while reducing SF162 binding relative to the corresponding backgrounds lacking S56R. Once S56R was present, however, additional CDRH2 substitutions could improve both affinities together. This explains why the S56R-containing genotypes can show positively correlated affinities (Figure 5C) despite the SF162-binding cost of S56R in the absence of T57P. In CH235.12, by contrast, additional substitutions in S56R-containing backgrounds tended to deepen the tradeoff, improving CH505TF binding while further reducing SF162 binding.

Together, these results show that the antigen-specific cost associated with S56R is contingent on both T57P and the surrounding CDRH2 sequence participating in distinct epistatic interactions that favor specialization in one antibody and concurrent affinity gains in the other. Whereas additional substitutions identified here reinforce the CH505TF–SF162 tradeoff in CH235.12, they can compensate this cost in 1NC9 and support improved binding to both antigens.

### Distinct mutational interactions shape affinity gains in the remaining antibodies

We next examined how individual mutations and their interactions contribute to affinity in the remaining antibodies. Among the VH1-2-derived antibodies, VRC01 showed approximately additive gains against both antigens, driven largely by N52K and S74Y (Figure S21). VRC-PG20 instead gained affinity primarily for SF162, with I51M and S54W accounting for much of the variation, while CH505TF binding remained near the detection floor (Figure S20). N49P7 differed from both: the variant retaining the inferred germline residues at all ten selected sites already bound both antigens strongly, so further acquisition of mature residues produced comparatively modest gains (Figure S22). Epistatic terms nevertheless accounted for an appreciable fraction of its affinity variation, illustrating that the relative contribution of epistasis need not reflect the absolute magnitude of affinity changes. VRC07 provided a particularly clear example of strong epistasis within an otherwise largely additive landscape. For CH505TF binding, H35N and S54F provided little benefit individually but strongly increased affinity when present together (Figure 6A-B, Figure S13). Matched-background comparisons show that the gains in binding affinity are strongly modulated by the interaction between S54F and H35N (Figure S14). In higher affinity backgrounds, the effect conferred by S54F yields relatively smaller gains and is more dependent on the presence of I51M, N52K, and G56A (Figure S15). G56A also altered the affinities of intermediate genotypes differently between antigens, though genotypes containing H35N, N52K, and S54F remained the highest-affinity category across the examined I51M/G56A backgrounds (Figure S13).

**Fig. 6.**
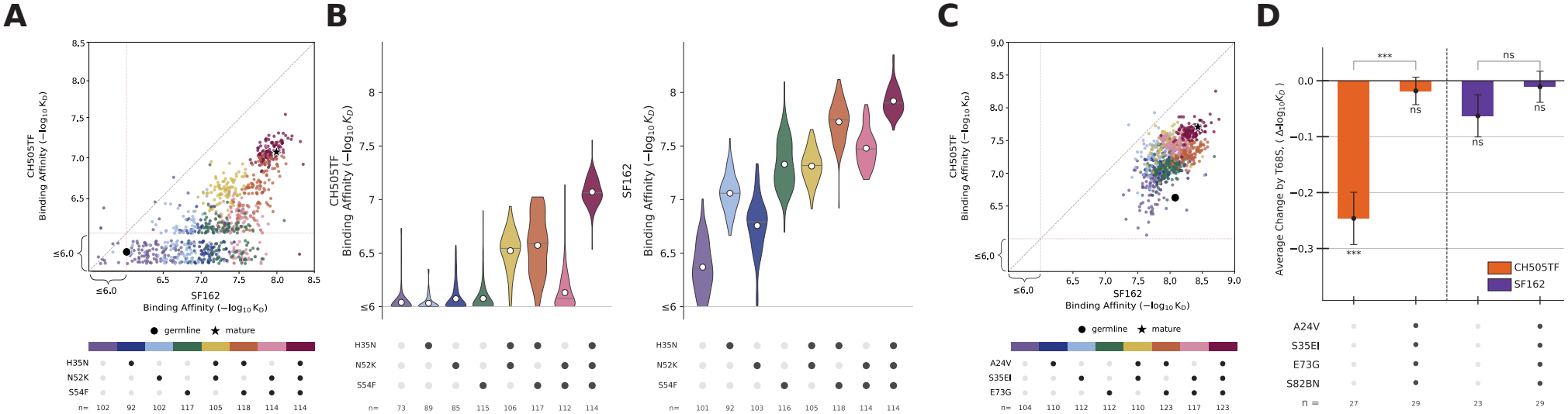
Epistatic interactions enable affinity gains in VRC07 and compensate a deleterious substitution in VRC13. **(A)** Binding affinities of VRC07 variants for CH505TF (vertical axis) and SF162 (horizontal axis), colored by the combination of H35N, N52K, and S54F present. **(B)** Affinity distributions for VRC07 variants carrying each combination of H35N, N52K, and S54F, shown separately for CH505TF (left) and SF162 (right). Variation at the remaining sites is pooled. Colors correspond to those in (A); white dots and gray lines indicate means and medians, respectively. H35N and S54F confer little benefit individually for CH505TF binding but substantially increase affinity when present together. **(C)** Binding affinities of VRC13 variants, colored by the combination of A24V, S35EI, E73G, and S82BN present. In (A) and (C), points represent replicate-averaged measurements for variants assayed against both antigens. Circles and stars mark the genotypes with all ten selected sites in the inferred germline and mature states, respectively. Dashed lines indicate assay detection limits. Affinities are expressed as −log_10_ *K*_*D*_, with *K*_*D*_ in molar units. **(D)** Mean effect of T68S on VRC13 binding to CH505TF (orange) and SF162 (purple), comparing matched-backgrounds in which A24V, S35EI, E73G, and S82BN are all absent or all present. Effects are calculated as the change in −log_10_ *K*_*D*_ upon acquisition of T68S between otherwise identical genotypes; negative values indicate reduced affinity. Asterisks below each bar report a two-sided paired *t*-test of germline against mature values within that group, testing whether the mean effect differs from zero; brackets report a two-sided unpaired *t*-test between the all-absent and all-present groups. All p-values are corrected for multiple comparisons by the Benjamini-Hochberg procedure (*, p < 0.05; **, p < 0.01; ***, p < 0.001; ns, not significant). Error bars represent standard errors. The four substitutions largely alleviate the background-averaged cost of T68S for CH505TF binding, whereas the reduction in its SF162-binding cost is not statistically significant. Sample sizes are indicated below the plots. Filled and pale dots beneath the panels denote mature and inferred germline identities at the indicated sites.

**Fig. 7.**
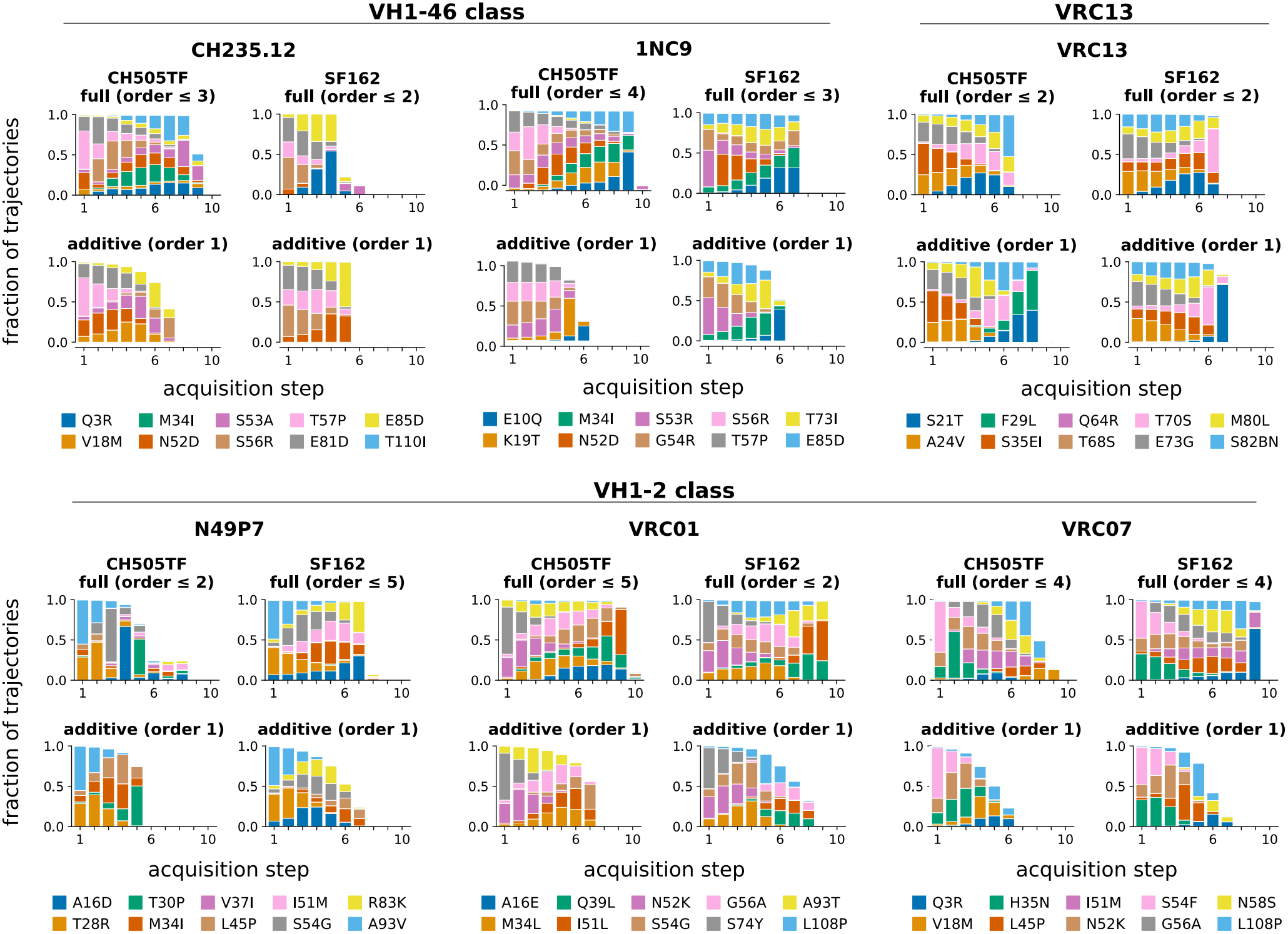
Epistasis and antigen identity alter simulated mutation acquisition order and the accessibility of maturation trajectories. Simulated mutation acquisition under the full epistatic and additive models for six antibodies binding to CH505TF or SF162. Trajectories begin with all ten selected sites in their inferred germline states and acquire mature-state substitutions sequentially, without reversions. Each step is sampled according to affinity-dependent Kimura fixation probabilities with *γ* = 0.5 and *N* = 1000 (Supplementary Methods). The maximum interaction order retained in each full model is indicated; additive models contain only first-order terms. Colored segments show the fraction of all simulated trajectories acquiring the indicated substitution at each step. Each trajectory contributes only until its first affinity-decreasing step, so total bar height gives the fraction that has continued without a decrease in affinity. Declining bar heights therefore reflect the exclusion of trajectories that have taken an affinity-decreasing step, rather than the absence of further beneficial mutations.

We found instances of somatic mutations that decreased affinity to both antigens. For example, L45P in NIH45-46 reduced affinity for both antigens on average (Figure 1B). In VRC13, there was a similar deleterious effect of T68S on CH505TF binding. Although the landscape of VRC13 was generally dominated by additive effects, the combination of A24V, S35EI, E73G, and S82BN largely alleviated the cost of T68S on CH505TF binding affinity (Figure 3A, Figure 6C-D). The corresponding reduction in the SF162-binding cost was not statistically significant. As in the VH1-46 antibodies, compensation was therefore antigen- and background-dependent, even where epistasis accounted for only a small fraction of overall affinity variation.

The other CDRH3-dominated antibody, VRC16, was more difficult to characterize because many measurements were at the assay detection floor (Figure 2). Nevertheless, most variants carrying both A50V and N73H showed measurable CH505TF binding, whereas either substitution alone did not produce a comparable pattern (Figure S23). Their combined benefit was therefore detectable despite the limited resolution of weaker-binding variants, although censoring prevented a precise assessment of the underlying interaction. Across these antibodies, epistatic interactions can thus substantially alter the effects of particular substitutions and the corresponding binding affinities.

### Epistasis and antigen identity shape accessible maturation trajectories

Recognizing the important effects of epistatic interactions, we next asked how the measured affinity landscapes constrain the acquisition of mutations during maturation. We simulated sequential mutation acquisition on the fitted landscapes, weighting each available substitution by a fixation probability governed by associated improvement in binding affinity. We then compared the trajectories resulting from both the full set of additive and epistatic coefficients of each best-fit regression model as well as from those resulting from only the corresponding additive coefficients (Figure 7; Supplementary Methods). We performed the same analysis when we swapped out truncation to additive coefficients in the reference-based model-basis to truncation on the background-averaged model-basis, i.e. after application of the Walsh-Hadamard transform (Figure S25). We obtain similar results when we use sequence-context aware mutation rates (52) (Figure S27). To identify paths of monotonic affinity improvement, we retained each trajectory only until its first affinity-decreasing step. The resulting distributions describe both the order in which mutations are acquired and the fraction of trajectories that continue along an uninterrupted affinity-increasing path.

We found that epistasis changes both mutation acquisition order and the number of successive steps that can monotonically improve affinity. For 1NC9–CH505TF, the full epistatic model sustains most trajectories through substantially more steps than the additive model, with S56R and T57P fixing earlier during maturation in the full epistatic model. A similar extension is apparent for VRC07–SF162: a substantial fraction of full-model trajectories continues through late acquisition steps, whereas additive trajectories decline much earlier. Epistasis does not invariably extend accessible paths, however. For VRC13–CH505TF, the retained trajectories terminate earlier under the full model than under the additive model. These differences reflect the dependence of mutational effects on preceding substitutions, which can either enable or undermine subsequent affinity gains. These results may be surprising, as the variance in these two libraries is predominantly explained by additive effects, so one might expect that the evolutionary trajectories would not change if we remove epistatic effects. Variance partitioning by interaction order summarizes the total contributions of interactions to affinity variance across the entire library composed of 2^10^ genotypes; in contrast, evolutionary trajectories only sample 10 steps at most, always starting from the germline. Interactions accounting for relatively little overall affinity variation can therefore substantially alter the accessibility of individual substitutions. Across the 12 complexes, the epistatic share of affinity variance showed little association with changes in trajectory survival (Figure S26A,C). Complexes with greater epistatic variance did, however, tend to show larger shifts in which mutations were acquired at a given step among surviving trajectories (Figure S26B,D).

Selection for antigens in specific orders also changes which mutations are acquired, with particularly notable consequences in 1NC9. Under SF162 selection in the full epistatic model, N52D, S53R, and G54R are prominent early acquisitions, whereas S56R and T57P are rarely represented along the retained affinity-increasing trajectories (Figure 7). As shown above, the former substitutions can improve SF162 affinity while positions 56 and 57 remain in their germline states, with little detectable improvement in CH505TF binding. Thus, selection for SF162 affinity predominantly favors a route that bypasses the S56R/T57P-containing backgrounds although additional CDRH2 substitutions support strong binding to both antigens.

To examine whether establishing particular intermediates alters subsequent accessibility, we compared antigen-selection schedules with and without specified substitutions already present at the start of the simulation (Supplementary Methods, “Simulations of affinity maturation”). For 1NC9, starting with S56R and T57P results in a high total maturation probability across antigen-selection schedules (Figure S24). Once these substitutions were present, subsequent maturation was therefore less sensitive to which antigen imposed selection. Conditioning on the same substitutions in CH235.12 left pronounced differences among schedules, consistent with the persistent tradeoff between CH505TF and SF162 binding in that antibody.

These results suggest that an immunogen’s ability to select immediate affinity gains may differ from its ability to promote mutations that may confer subsequent affinity gains. In 1NC9, SF162-directed selection can improve affinity without favoring acquisition of S56R and T57P, even though backgrounds carrying both substitutions support subsequent gains against both antigens. More generally, the simulations suggest that sequential immunogen design should consider which intermediates an antigen favors and what subsequent affinity gains those intermediates permit.

## Discussion

Here we measured combinatorial affinity landscapes for nine HIV-1 bnAbs to ask how interactions among somatic mutations affect binding to different antigens. We find considerable variation among antibodies, even among those with the same germline V gene and parallel somatic mutations. In some cases, we find that mutations improve binding to both antigens in a largely additive manner. In others, the effects of mutations are strongly context dependent. This is particularly clear in the VH1-46 antibodies that we investigated here, CH235.12 and 1NC9, where S56R and T57P alter the relationship between CH505TF and SF162 binding. These antibodies illustrate two distinct consequences of epistasis: additional mutations can reinforce a tradeoff between antigens, or they can compensate it and allow affinity to both antigens to increase.

The tradeoff in CH235.12 binding between SF162 and CH505TF crucially depends on the S56R mutation, but not through a straightforward cost on SF162 binding. In relatively unsubstituted focal backgrounds, S56R can benefit SF162 binding; its cost rather emerges as other mature residues accumulate. Conversely, those residues have little detectable benefit for CH505TF binding without S56R. Thus, the mutations that improve autologous binding also change the effect of S56R on heterologous binding. In 1NC9, S56R again imposes an SF162-binding cost in many backgrounds, but T57P and the other CDRH2 substitutions can relieve this cost. This dependence on background means that an antigen-specific tradeoff cannot always be assigned to a particular mutation, or even to a particular pair of mutations. It can instead arise from the combination of changes made during maturation. Previous studies of anti-influenza antibodies found that sets of interacting mutations were required to acquire affinity for additional antigens (31, 32). Here, we find that acquiring such mutations can also change whether further affinity gains against different antigens are compatible.

These interactions have consequences for which mutations selection is likely to favor, which may have consequences for vaccine design. In our 1NC9 simulations, selection for SF162 binding rarely favored S56R and T57P along strictly affinity-increasing paths. Other CDRH2 mutations provided an alternative means of improving SF162 affinity while CH505TF affinity remained low. Yet those same mutations could improve both affinities in backgrounds carrying S56R and T57P. Thus, in this case, failure to acquire S56R and T57P does not prevent a strong response to the selecting antigen, even though it may limit recognition of heterologous antigens. This also serves to elucidate the strong effect of the order of antigen exposure on bnAb evolution. An antigen that favors S56R and T57P might establish a background in which subsequent selection for SF162 binding also improves CH505TF binding. Consistent with this possibility, simulated 1NC9 maturation was less sensitive to variations in antigen-selection schedule when the S56R and T57P substitutions were already present.

The contrast between 1NC9 and CH235.12 is relevant to efforts to elicit VH1-46-derived bnAbs through vaccination. CH235 has been a useful vaccine template: its lineage is well characterized, and CH235-based immunogens have elicited related CD4-mimicking precursors in macaques (12, 21). However, successful precursor recruitment leaves open the question of how readily those antibodies can mature toward broad recognition. Our results suggest that CH235.12 may be a more difficult template for this later stage than an antibody in which additional substitutions compensate antigen-specific costs. Such costs may make that endpoint harder to reach by vaccination, because mutations favored by one immunogen can reduce affinity for another. We cannot establish that 1NC9 would be easier to elicit, but the comparison gives a reason to examine maturation intermediates when evaluating alternative VH1-46 targets, including the recently described light-chain-associated classes (53). Additionally, these findings motivate a deeper examination of what features of the 1NC9 background (e.g. the light chain, CDR3, unsampled somatic mutations) allow for the compensation of the emergent cost of S56R.

For elicitation of 1NC9-like bnAbs, a specific possibility is to select S56R and T57P before prolonged exposure to an antigen that permits affinity gains without them. This would require an immunogen that favors acquisition of the substitutions in the relevant precursor background; simply presenting an antigen recognized by the mature antibody may be insufficient. Work on CH235 boosting immunogens has already shown that antigen engineering can alter selection of CDRH2 mutations, including S56R (24). Our results suggest testing how these selective effects change across partially matured antibodies and whether the mutations selected preserve binding to other Envs. They also caution against transferring a mutation-targeting strategy directly between related antibodies: favoring the same two substitutions could facilitate concurrent affinity gains in 1NC9 while leaving a persistent tradeoff in CH235.12.

Although the strongest antigen-dependent interactions occurred in the VH1-46 antibodies, epistasis also affected maturation in landscapes that were largely additive. For example, VRC07 had a strong interaction between H35N and S54F for CH505TF binding, and its SF162 simulations supported substantially longer affinity-increasing trajectories under the full model than under the additive model. Epistasis had the opposite effect in VRC13 against CH505TF, where retained trajectories ended earlier under the full model. A small contribution of epistasis to total phenotypic variation in a given set of genotypes can therefore still have a substantial effect on the acquisition of particular mutations. This is because evolution operates locally rather than globally: the accessibility of mutations is determined by their effects on the particular backgrounds of a maturing lineage, not by their average effects across the whole sequence space. Variance partitioning weights all genotypes equally, whereas selection concentrates lineages within a small, affinity-biased subset of backgrounds. An interaction confined to a few genotypes therefore contributes little to the total variance, yet it can determine whether a substitution is beneficial at the step at which it would otherwise be acquired, and thus whether a trajectory continues or terminates. Summary measures of the overall magnitude of epistasis are consequently poor predictors of its influence on the mutational paths available during maturation (28, 46).

Our study includes several limitations. Our experiments sample only a small part of the sequence space available during antibody evolution. We varied ten heavy-chain sites per antibody while keeping the remaining sequence fixed, so these landscapes do not reconstruct complete maturation from naive precursors. Additional heavy- or light-chain substitutions could compensate the tradeoffs observed here or introduce others. We only assayed binding affinity to two monomeric gp120 antigens; it is unclear how and if the patterns observed here extend to other antigens. Despite the fact that these CD4bs bnAbs generally do not have interprotomer contacts, binding to native trimer may differ due to e.g. glycan positioning (54). However, consistent with related work (43), using gp120 monomers allows us to avoid potential measurement artifacts associated with avidity, as the yeast densely display scFvs on their surface (55). While we measure binding, and not neutralization, antigen binding is the phenotype under selection during germinal center evolution (56), and thus is the relevant quantity to understand the evolutionary dynamics of bnAbs. Our simulations are a highly simplified model of evolutionary dynamics on our measured affinity landscapes, and thus may differ in important ways from germinal-center evolution; e.g. excluding paths with transient affinity costs (27). Mutation supply, binding kinetics, and competition among clones could all change which intermediates are accessible and which lineages eventually prevail (57, 58).

The contrast between CH235.12 and 1NC9 suggests that the difficulty of eliciting a bnAb can depend on whether antigen-specific costs are compensated during maturation. In 1NC9, the mutations that permit strong binding to both antigens can be bypassed while affinity for one antigen continues to improve; in CH235.12, further maturation can deepen the tradeoff. Such context-dependence and tradeoffs may help to explain the rarity of bnAbs (59, 60). Determining when these key combinations become beneficial, and how tradeoffs can be avoided through compensation, could help explain why some responses develop breadth while others remain restricted despite continued affinity maturation.

## Methods

See Supplementary Methods.

## Code and data availability

All data and code can be found at github.com/desai-lab/ls50-hiv-bnabs.

## Author Contributions

J.A.A., E.N., A.W.M., and M.M.D. designed research; J.R.P. through K.B.H., J.A.A., and T.R.-B. performed research; A.J.P. contributed new analytic tools; J.R.P. through S.Z.Z. analyzed data; and J.R.P., W.-G.Y., J.M., J.A.A., and M.M.D. wrote the paper.

## Acknowledgements

This project was conducted as part of a year-long undergraduate course at Harvard University (LS50: Integrated Science). We would like to thank the LS50 course staff and the staff of the Jeremy Knowles Teaching Laboratories for exceptional support. We acknowledge support from LS50 course funds.

The order of co-first authors was determined by random lottery. The students of LS50 are listed in alphabetical order.

This project has received funding from the European Research Council (ERC) under the European Union’s Horizon Europe research and innovation programme (Grant agreement ID: 101224126). J.A.A. acknowledges support from the Harvard University Center for AIDS Research (CFAR), an NIH funded program (P30 AI060354), which is supported by the following NIH Co-Funding and Participating Institutes and Centers: NIAID, NCI, NICHD, NIDCR, NHLBI, NIDA, NIMH, NIA, NIDDK, NINR, NIMHD, FIC, and OAR. The content is solely the responsibility of the authors and does not necessarily represent the official views of the National Institutes of Health. J.R.P. and J.M. acknowledge support from the Harvard College Research Program (HCRP). A.J.P. acknowledges support from the National Science Foundation Graduate Research Fellowship Program (grant no. DGE 2140743). Any opinions, findings, and conclusions or recommendations expressed in this material are those of the author(s) and do not necessarily reflect the views of the National Science Foundation.

We thank the protein production facility of the Duke Human Vaccine Institute for providing us with the biotinylated gp120 antigens. All PacBio and Illumina sequencing was performed by the Harvard University Bauer Core Facility (RRID:SCR_022656).

