## Supporting Information for "Epistasis generates antigen-specific tradeoffs and reshapes accessible maturation paths in HIV-1 bnAbs"

***These authors contributed equally to this work.**
**[†]To whom correspondence should be addressed: joaoascensao@g.harvard.edu**


##### This PDF file includes:

Supplementary Methods
Figs. S1 to S27
Table S1
SI References

### List of Figures



| | | |
|---|---|---|
| S1 | Average Change in Binding Affinity Across Nine Libraries | 9 |
| S2 | Replicate vs. Replicate Plot of Nine Libraries | 9 |
| S3 | Observed Against Predicted Binding Affinity for All 18 Complexes | 10 |
| S4 | Site-Dependent Failure of Model Fit in the Three Excluded Antibodies | 10 |
| S5 | Relationships between binding affinity and structural distances | 11 |
| S6 | S56R and T57P-dependent maturation of 1NC9 and CH235.12 | 12 |
| S7 | Matched-background effects of the S56R and T57P double mutation | 13 |
| S8 | K19T rescues the SF162 affinity penalty | 14 |
| S9 | Frequency of mutations across binding affinity bins in 1NC9 | 14 |
| S10 | Binding Affinity by Mature-State Residue Count ± T57P (1NC9) | 15 |
| S11 | Binding Affinity by Mature-State Residue Count ± T57P (CH235.12) | 15 |
| S12 | Effect of site 54 mutations across backgrounds | 16 |
| S13 | VRC07: Antigen-specific epistatic effects | 17 |
| S14 | VRC07: Diminishing returns of S54F | 18 |
| S15 | VRC07: H35N and antigen identity determine how N52K modifies the marginal effect of S54F | 19 |
| S16 | NIH45-46: Contingent antigen-dependent L45P–N52K incompatibility | 20 |
| S17 | NIH45-46: N52K×L45P interactions | 21 |
| S18 | NIH45-46: Effect of L45P across backgrounds | 22 |
| S19 | NIH45-46: S54G and I51L partially reduce the L45P penalty in N52K-mutant backgrounds | 23 |
| S20 | VRC-PG20 Antigen-Antigen Binding Landscape by I51M and S54W | 24 |
| S21 | VRC01 Antigen-Antigen Binding Landscape by N52K and S74Y | 25 |
| S22 | N49P7 Antigen-Antigen Binding Landscape by M34I and S54G | 26 |
| S23 | VRC16 Library Synergistic Pair | 27 |
| S24 | Accessibility of evolutionary trajectories | 28 |
| S25 | Background-averaged additive affinity landscapes | 29 |
| S26 | Epistatic share of total latent binding-affinity variance and simulated maturation trajectories | 30 |
| S27 | Antibody maturation trajectories with sequence-dependent somatic mutation rates | 31 |



### List of Tables



| | | |
|---|---|---|
| S1 | Rank correlations between model coefficients and structural distance | 32 |

### Supplementary Methods

**Design and construction of bnAb libraries.** We initially designed combinatorial libraries for fifteen HIV-1 bnAbs by varying ten selected sites in each heavy-chain variable region between their inferred germline and mature amino acid identities. Groups of students in a first-year Harvard life sciences course (LS50) were each assigned a bnAb library to design and construct. Six of the fifteen libraries had issues during assembly, so we moved forward with nine libraries. We only chose somatic substitutions that could be introduced by a single nucleotide change from the inferred germline codon. For VH1-2- and VH1-46-class antibodies, whose paratopes are dominated by CDRH2, we included all eligible substitutions within the CDRH2 loop. The remaining sites were selected to sample mutations distributed across both the linear sequence and three-dimensional structure. For CDRH3-dominated antibodies, selected sites were distributed throughout the variable region.

Antibody libraries were displayed using a yeast-based single-chain variable fragment (scFv) surface display system (1), as previously described by Phillips et al. (2021) (2). We first constructed the scFv expression plasmids, one for each bnAb library, that contained a ccdB negative-selection cassette flanked by BsaI restriction sites (replacing the heavy chain region), alongside an unedited region which contained a (BsaI site)-ccdB-(BsaI site)-Ser(Gly$_4$ Ser)$_5$-VL-c-myc tag construct. Downstream of the terminator for this construct, we added another ccdB negative-selection cassette flanked by PaqCI restriction sites, which we used to introduce DNA barcodes into the plasmid.

We first barcoded the plasmid. We ordered oligonucleotides from IDT with the sequence: ATGGGGT TCGGTAT GCGCACC TGCTGACGAA XXXXXXX NSW NNNSW NNNSW NNNSW NNNSW NNNSWN CTGATAC GGCAGGT GAAGGC TCCCCG AGACGAT, where XXXXXXX represents a 7-mer “mini-barcode” that was constant and unique to each bnAb library. Each fragment was flanked by PaqCI recognition sites and priming sites to amplify the oligos. All pools were amplified using KAPA HiFi DNA polymerase (Roche; 07958838001) according to the Twist Biosciences protocol, with 10 PCR cycles, a 15 s extension step, and an annealing temperature of $62^\circ$C. All amplified products were purified using a GeneAid PCR cleanup kit (DP100). Golden Gate assembly reactions were performed using PaqCI (NEB; R0745S) and T4 DNA ligase (NEB; M0202S), with plasmid backbone and barcode fragment combined at a 1:4 molar ratio. Reactions underwent 10 cycles of 5 min at $37^\circ$C followed by 5 min at $16^\circ$C, with a final incubation at $60^\circ$C for 5 min. The assembled library was purified using a GeneAid PCR cleanup kit (DP100) and electroporated into One Shot ccdB Survival cells, made electrocompetent via a glycerol-mannitol density step centrifugation protocol (3), and selected on LB/Agar/Carbenicillin plates. This yielded approximately $10^6$ colonies per library, on average. Plasmid DNA was extracted using a GeneAid mini plasmid kit (PDH100). We verified correct barcoding by low-coverage ($\sim 3000 \times$ coverage) nanopore sequence of the resulting plasmid library.

After we obtained the barcoded plasmid library, we cloned in the combinatorial heavy chain library. For each antibody library, we ordered one IDT oPool containing three oligos (with mixed bases) for combinatorial Golden Gate assembly. The three oligos each spanned approximately one third of the heavy chain sequence. At positions with a somatic mutation, we specified that the position should be synthesized with a mixed base such that half of all sequences would express the mature amino acid at that position, and the other half would express the germline amino acid. Each fragment was flanked by BsaI recognition sites and priming sites to amplify the oligos. All pools were amplified using KAPA HiFi DNA polymerase according to the Twist Biosciences protocol, with 10 PCR cycles, a 15 s extension step, and an annealing temperature of $62^\circ$C. All amplified products were purified using a Zymo DNA Clean & Concentrator-5 Kit (D4004). Golden Gate assembly reactions were performed using the NEBridge Golden Gate Assembly Kit (BsaI-HF v2), with the barcoded plasmid library and insert fragments combined at a 1:4 molar ratio. Reactions underwent 60 cycles of 5 min at $37^\circ$C followed by 5 min at $16^\circ$C, with a final incubation at $60^\circ$C for 5 min. The assembled library was purified using a Zymo DNA Clean & Concentrator-5 Kit (D4004) and electroporated into NEB 10-beta electrocompetent *E. coli* according to the manufacturer’s protocol, selected on LB/Agar/Carbenicillin plates, yielding approximately $10^6$ total colonies on average.

The transformed bacteria were subsequently pelleted, and plasmid DNA was extracted using a GeneAid mini plasmid kit (PDH100). The resulting plasmid libraries were then transformed into the *S. cerevisiae* surface-display strain EBY100 using the Gietz and Schiestl protocol (4). We selected for reversal of tryptophan auxotrophy by plating on SDCAA (6.7 g/L YNB without amino acid [VWR; 90004–150], 5 g/L ammonium sulfate [Sigma-Aldrich; A4418], 2% dextrose [VWR; 90000–904], 5 g/L Bacto casamino acids [VWR; 223050], 1.065 g/L MES buffer [Cayman Chemical; 70310], and 100 mg/L ampicillin [VWR; V0339]) + 2% agar plates.

Subsequently, we pooled all of the yeast display bnAb libraries together at equal cell numbers. We then downsampled the pooled library to approximately 5000 clones per bnAb (i.e. about five unique DNA barcodes per sequence variant). We did this by transferring an appropriate amount of the culture to 100 mL molten SDCAA medium containing 0.3% SeaPrep agarose (VWR; 12001–922). The mixture was distributed as a thin layer in a 250 mL baffled flask and allowed to solidify on ice for 2 hours. Flasks were subsequently incubated at $30^\circ$C for 48 hours to promote spatially dispersed colony growth within the three-dimensional agarose matrix. Following incubation, the flasks were shaken for 1 hour to disperse the cultures, and cells were collected by centrifugation.

**Long-read sequencing.** We first needed to associate the scFv sequence identity of each member in the pooled and downsampled library to their corresponding, linked barcode sequence. To that end, we performed long-read PacBio amplicon sequencing on amplicons that spanned the entire scFv gene to the barcode. We first extracted plasmid DNA from the pool and downsampled yeast display library using the Zymo Yeast Plasmid Miniprep II kit (Zymo Research; D2004), following the manufacturer’s instructions. We then amplified the aforementioned amplicon region with Q5 DNA polymerase (NEB; M0491S) for twenty cycles, according to the manufacturer’s instructions. Following the amplification, we ran the PCR product on a 1% agarose gel and cut out the band at the appropriate size. We extracted the DNA from the band with the Geneaid Gel/PCR DNA Fragments Kit (DF100). Fragment-size distributions were evaluated using a TapeStation 5000 HS system. The resulting purified and concentrated amplicon was sequenced on a PacBio SMRTcell 25M.

PacBio HiFi reads were converted from BAM to FASTQ format using `bam2fastq`. Reads were retained only if they contained an exact match to one of two orientation-specific pairs of constant sequences; reverse-oriented reads were reverse-complemented, and reads matching both pairs were discarded. The linked DNA barcode and heavy- and light-chain variable regions were extracted using their flanking constant sequences. Exact matches were used preferentially, with Edlib infix alignment allowing at most one edit per flank when an exact match was unavailable (5). Reads missing an extracted region were excluded, and barcode lengths were restricted to 40–70 nucleotides. Unique barcode sequences were clustered using Starcode in connected-component mode with a maximum Levenshtein distance of six between connected sequences (6). Original reads were then assigned to these barcode clusters, and clusters containing fewer than ten reads with nonmissing barcode and variable-region sequences were excluded.

Within each barcode cluster, heavy- and light-chain sequences were clustered separately by connected components, linking sequences separated by at most five edits. For each chain, the largest component was required to contain at least 75% of the cluster's reads. A separate consistency filter aligned all heavy-chain sequences and all light-chain sequences in the barcode cluster using SPOA (7). Up to 20 randomized input orders were evaluated, retaining the alignment with the highest sum-of-pairs score; the search stopped after five trials if their scores were identical. For retained clusters, heavy- and light-chain consensus sequences were inferred from their respective largest sequence components using a custom likelihood calculation over the four nucleotides and a gap state. Substitution probabilities were derived from Phred scores, with fixed insertion and deletion probabilities of 0.001 and 0.0005, respectively; columns assigned to the gap state were omitted. The barcode consensus was inferred using the same procedure from reads in the largest heavy-chain component. Consensus barcodes and their associated variable-region sequences, together with the observed barcode sequences from those heavy-chain components, formed the reference for Illumina barcode assignment. The mean and median coverage per barcoded variant was 152 and 90 reads, respectively. The 25th and 75th percentile of coverage was 47 and 186 reads, respectively.

**Tite-Seq assays.** Tite-Seq assays were conducted following the general methodology of Phillips et al. (2021) (2), with two independent biological replicates performed for each of two gp120 antigens—SF162 and CH505TF. Biotinylated gp120 proteins were obtained from the Duke Human Vaccine Institute (DHVI) Protein Production Facility. Briefly, avi-tagged gp120 proteins were produced in HEK293F cells, purified, and biotinylated *in vitro* with BirA.

For each antigen and replicate, antibody libraries were assayed at either 11 (CH505TF) or 12 (SF162) antigen concentrations separated by half-$\log_{10}$ intervals, from $10^{-5.5}$ to $10^{-10.5}$ or $10^{-11}$ M, respectively. The lower concentration limit was chosen such that binding was negligible for even the tightest-binding members of the library. An additional sorting experiment was performed for the first CH505TF replicate, in which cells were partitioned into four bins according to antibody expression, measured using the Myc–FITC signal.

Frozen stocks of the final pooled and downsampled yeast library, prepared by combining 450 $\mu L$ of culture medium with 150 $\mu L$ 75% glycerol and stored at -80$^\circ$C, were thawed and inoculated into SDCAA medium. Cultures were grown with rotation at 30$^\circ$C for 22 h. To induce scFv surface expression, the resulting cultures were diluted to an optical density of 0.67 in 5 mL SGDCAA medium (6.7 g/L YNB, 5 g/L ammonium sulfate, 2% galactose, 0.1% dextrose, 5 g/L Bacto casamino acids, 1.065 g/L MES buffer, and 100 mg/L ampicillin). Induced cultures were incubated for approximately 19–22 h, reaching a final optical density of approximately 2.

Following induction, yeast libraries were incubated with biotinylated gp120 at the concentrations specified above. Each labeling reaction contained 700 $\mu L$ of cells at $OD_{600} = 1$. Samples were pelleted, washed twice in PBSA, and resuspended in PBSA containing the appropriate gp120 concentration. Antigen binding was allowed to equilibrate overnight at 4$^\circ$C with shaking. An unlabeled library was included as a negative control.

After antigen incubation, cells were collected by centrifugation at $5000 \times g$ for 10 min at 4$^\circ$C. Samples initially exceeding 1 mL were transferred to Eppendorf tubes, and all samples were washed twice with PBSA. Surface expression of the scFv was quantified using anti-cMyc–FITC antibody (Miltenyi Biotec; 1:50 dilution), and bound gp120 was labeled with Streptavidin–RPE (Thermo Fisher, S866; 1:100 dilution). All samples were incubated for approximately 30 minutes at 4$^\circ$C in the dark. Additional single-color controls were prepared to evaluate spectral overlap: cells exposed to the highest gp120 concentration were stained with Streptavidin–RPE alone, and an unlabeled library sample was stained with anti-cMyc–FITC antibody alone.

Fluorescence-activated cell sorting was carried out using a BD FACSAria II equipped with a fixed 85-$\mu m$ nozzle and 405, 440, 488, 561, and 635 $nm$ lasers. We used the single-color controls to calculate the necessary fluorescence compensation. Before sorting, cells were gated using forward- and side-scatter measurements (FSC and SSC) to exclude dead cells and doublets. Only cells within the FITC-positive population were retained for subsequent sorting. For each antigen concentration, FITC-positive cells were partitioned into four fluorescence bins according to their Streptavidin–RPE signal. The threshold defining bin 1 was established using the anti-cMyc–FITC-only negative control so that 99.9% of cells fell within this bin. The remaining three bins were defined separately for each antigen concentration, with boundaries chosen to distribute the cells outside bin 1 approximately equally among bins 2, 3, and 4 ($\sim$33.3% per bin). Approximately $2 \times 10^6$ cells were collected per concentration into polypropylene tubes containing 1 mL of 2$\times$ SDCAA supplemented with 1% BSA. Sorted samples were maintained on ice until recovery.

Following sorting, collected cells were centrifuged at $5000 \times g$ for 10 min, and supernatants were carefully removed without disturbing the pellets. Each pellet was resuspended in 4 mL SDCAA and cultured with rocking at 30$^\circ$C until late logarithmic growth phase ($OD_{600} \approx 0.6$–1.2). Pellets were subsequently stored at -20°C. Plasmid DNA was recovered using the Zymo Yeast Plasmid Miniprep II kit (Zymo Research; D2004), following the manufacturer's instructions.

To quantify the representation of individual antibody variants across fluorescence bins and antigen concentrations, recovered plasmids were processed using a previously developed two-stage PCR library preparation procedure (2, 8, 9). In the first stage, primers flanking the DNA barcode sequence were used to introduce unique molecular identifiers (UMIs), inline sample indices, and partial Illumina adapter sequences. This amplification was performed for two cycles using Q5 DNA polymerase (NEB; M0491S). After purification of the resulting amplicons, a second fifteen-cycle PCR using KAPA HiFi polymerase was used to complete the sequencing adapters by incorporating full Illumina i5 and i7 index sequences.

The amplified sequencing libraries were purified using a 1.2× Aline bead cleanup and quantified using a SpectraMax i3 plate reader. Purified products were pooled at molar concentrations proportional to the number of cells sorted into that sample, and their fragment-size distributions were evaluated using a TapeStation 1000 HS system. All samples from the same gp120 assay, across the two replicates, were pooled together. Final library concentrations were independently quantified by the Harvard Bauer Sequencing Core via qPCR. Each of the two pools was sequenced on a NovaSeq X 25B lane, 150×2, with a ∼2% PhiX spike-in.

Paired-end Illumina reads were merged using NGmerge (10), specifying a minimum overlap of 80 nucleotides. Both inline sample indices were required to match their expected sample-specific sequences within a Levenshtein distance of one; on average, approximately 5% of reads had incorrect inline indices, and were discarded. The first and last eight nucleotides of each merged read were extracted as paired unique molecular identifiers (UMIs). Library barcodes were extracted between flanking constant sequences, using exact matches preferentially and allowing at most one edit per flank with Edlib (5). Reads were excluded if barcode extraction failed. Reads in the undetermined sequencing files were evaluated for recovery by parsing the i7 and i5 sequences from their original FASTQ headers and removing the terminal two nucleotides from each index. Exact index matches were accepted preferentially; otherwise, each index was required to have a unique expected match within two edits. Reads whose index pair identified a sample on the corresponding plate were subjected to the same inline-index, barcode-extraction, and contamination filters and combined with that sample. Identical combinations of barcode and paired UMIs were initially aggregated, retaining their read multiplicities.

Illumina barcodes were assigned first by exact matching to PacBio consensus barcodes and then to retained observed PacBio barcode sequences. Remaining barcodes were processed by Starcode connected-component clustering of unmatched sequences together with reference consensus barcodes at the same distance threshold (6). Unmatched sequences in a component containing reference barcodes were assigned to the component's canonical barcode if it was a reference, or otherwise to the first reference barcode listed in the component. Within each assigned barcode group and sample, paired UMIs were deduplicated by connected components: two UMI pairs were linked when their first UMIs differed by at most two edits and their second UMIs also differed by at most two edits. Each component contributed one molecular count, independent of read multiplicity. Unassigned barcodes were clustered separately at a maximum edit distance of four, followed by UMI deduplication within each barcode cluster, and their molecular counts were summed into an undetermined category. Molecular counts were assembled into barcode-by-sample tables for each experiment, with missing entries filled with zero. The mean and median molecular count of barcodes per sampled cell was 62 and 50, respectively.

**Inference of binding affinity.** To estimate the dissociation constant ($K_D$) of each antibody variant, we fit Hill curves to the concentration-dependent mean log fluorescence, using fluorescence as a proxy for antigen binding. For each variant $s$ at antigen concentration $c$, the mean log fluorescence $\hat{F}_{s,c}$ was estimated by averaging fluorescence values across the four sorting bins, weighted by the inferred fraction of cells belonging to that variant in each bin. Specifically, the mean (natural) log fluorescence of bin $b$, denoted $F_{b,c}$, was weighted by the estimated bin occupancy probability $p_{b,s,c}$. To calculate these probabilities, we first estimated the number of cells corresponding to each variant in each bin by multiplying the total number of sorted cells $C_{b,c}$ by the fraction of sequencing reads assigned to that variant, $R_{s,b,c}/R_{\text{tot},b,c}$. These estimates were then normalized across all four bins to obtain the distribution of cells associated with each variant:

$$\hat{F}_{s,c} = \sum_{b=1}^{4} F_{b,c} p_{b,s,c},$$

$$p_{b,s,c} = \frac{C_{b,c} \left( \frac{R_{s,b,c}}{\sum_{s'} R_{s',b,c}} \right)}{\sum_{b'=1}^{4} C_{b',c} \left( \frac{R_{s,b',c}}{\sum_{s'} R_{s',b',c}} \right)}.$$

Uncertainty in the estimated mean fluorescence was calculated by propagating two sources of variation: (i) sequencing sampling uncertainty, $\delta p_{b,s,c}$, modeled using Poisson statistics, and (ii) within-bin fluorescence variability, $\delta F_{b,c}$, estimated from the standard deviation of log fluorescence measurements within each bin. Assuming these contributions were independent, the combined uncertainty was calculated as

$$\delta \hat{F}_{s,c} = \sqrt{\sum_{b=1}^{4} \left[ (\delta F_{b,c} p_{b,s,c})^2 + (F_{b,c} \delta p_{b,s,c})^2 \right]}.$$

The resulting concentration-dependent fluorescence measurements were fitted to a Hill binding model with a fixed Hill coefficient of one:

$$\hat{F}_{s,c} = \ln\left(A\frac{c}{c+K_D}+B\right).$$

Here, $B$ denotes the background fluorescence in the absence of detectable binding, while $A$ represents the increase in fluorescence between background and antigen saturation.

Model parameters were estimated independently for each replicate by weighted least-squares optimization using the `scipy.optimize.curve_fit` function (11). Parameter bounds were specified as $1 \leq A \leq e^{22}$, $\bar{F}_0 - \delta F_0 \leq B \leq \bar{F}_0 + \delta F_0$, and $10^{-13} \leq K_D \leq 10^{-2}$. Here, $\bar{F}_0$ and $\delta F_0$ represent the mean and standard deviation of the background fluorescence distribution, respectively. Initial values were set to $A = e^{10}$, $B = \bar{F}_0$, and $K_D = 10^{-7}$. Following fitting, we pinned variants with an inferred $K_D$ above $10^{-6}$ M to that boundary. We next applied a goodness-of-fit filter to all variants, excluding those with a standard error of the $K_D$ estimate $\geq 1$ and those above the measurement floor with Hill-curve fits of $R^2 < 0.8$. Final affinity estimates were calculated as the mean of the two replicate $-\log_{10} K_D$ measurements.

#### Reference-based epistatic model.

***Tobit censored-regression model.*** We modeled binding affinity as a function of genotype separately for each antibody-antigen complex. Measured binding affinity was expressed as the negative base-10 logarithm of the dissociation constant $(-\log_{10} K_D)$, so that larger values correspond to tighter binding. Measurements at or below the assay detection floor $(-\log_{10} K_D = 6.0)$ were treated as left-censored, because the assay does not resolve affinities weaker than this bound. The concentration limits of our high-throughput titration assay were designed such that we could faithfully measure the strongest binders in our library such that we do not need to do right-censoring.

We fit a Tobit model (12), a linear regression that accounts for left-censored observations, to the $(-\log_{10} K_D)$ measurements. The linear predictor contained an intercept, the ten single-site terms, and all interaction terms among distinct sites up to a chosen order, so that order 1 represents single-mutation effects, order 2 adds pairwise epistasis, and higher orders add successively higher interactions through order 5 (equation 1). To the Tobit log-likelihood we added an elastic-net penalty (13), a weighted sum of L1 and L2 penalties on the coefficients, and estimated parameters by maximizing the penalized log-likelihood.

***Model selection.*** We selected the interaction order and the two penalty strengths for each complex by leave-one-group-out cross-validation on every combination of order 1 up through order 5 (did not go higher due to computational tractability) and penalty pair, with each of the L1 and L2 strengths drawn from the grid of 0, 0.001, 0.01, 0.1, 1, and 10. We held out all replicate measurements of one genotype, fit the model to the remaining data, and recorded the contribution of the held-out measurements to the Tobit negative log-likelihood. Summing this contribution over every genotype gave one cross-validation score for that order and penalty combination.

We held out whole genotypes rather than individual measurements to prevent leakage between the training and test sets due to the correlation of replicate measurements. For each complex, we selected the order and penalty combination that minimized the summed score. Fits for different complexes, orders, and penalty combinations are independent, and we computed them in parallel on a high-performance computing cluster. The reported coefficients pertaining to the best model chosen for each complex were used whenever reporting predicted binding affinities or producing simulations for the purposes of having a combinatorially complete landscape.

***Variance partitioning by interaction order.*** We asked how much variation in binding affinity across each antibody library was attributable to additive effects and how much was attributable to interactions among sites. Because the assay assigns the same value to all affinities below its detection floor on the $-\log_{10} K_D$ scale, the recorded measurements can obscure differences among weak binders. We therefore partitioned variance on the latent affinity scale. For each antibody–antigen pair, we evaluated the selected Tobit model on all $2^{10} = 1{,}024$ genotypes, giving each genotype equal weight. Let $f(g)$ denote the predicted latent affinity of genotype $g$, before application of the assay floor. Following the background-averaged treatment of epistasis (14, 15), we expanded $f(g)$ in the Walsh–Hadamard basis. With $g_i = 0$ for the germline state and $g_i = 1$ for the mature state, the coefficient for a subset of sites $S$ is

$$a_S = 2^{-10} \sum_{g} f(g)(-1)^{\sum_{i \in S} g_i}.$$

Transforms were computed with a direct fast Walsh–Hadamard implementation in NumPy (16). Under uniform genotype weighting, the basis functions are orthogonal. The variance attributable to order $k$ is therefore $V_k = \sum_{|S|=k} a_S^2$, and the total variance of the fitted genotype means is $V_{\mathrm{G}} = \sum_{k=1}^{10} V_k$.

To express these contributions as fractions of the variance in a single latent replicate measurement, we used the latent-variable $R^2$ of McKelvey and Zavoina (17), as applied to Tobit regression by Veall and Zimmermann (18). Writing $\hat{\sigma}^2$ for the variance parameter estimated by the appropriate selected Tobit model, we obtained

$$R^2_{\mathrm{latent}} = \frac{V_{\mathrm{G}}}{V_{\mathrm{G}} + \hat{\sigma}^2} = \sum_{k=1}^{10} \frac{V_k}{V_{\mathrm{G}} + \hat{\sigma}^2}.$$

We report each summand as a percentage of total latent variance. The first-order term gives the additive share, and the sum over orders $k \geq 2$ gives the epistatic share.

**Structural analysis.** Structural distances were calculated from available co-crystal structures of somatically matured Fab–gp120 complexes for five antibodies: CH235.12 (PDB 5F96) (19), VRC13 (PDB 4YDJ) (20), VRC01 (PDB 3NGB) (21), VRC07-G54F (PDB 4OLV) (22), and N49P7 (PDB 6BCK) (23). The VRC07-G54F structure does not use the exact same sequence as the one investigated in this work (VRC07-523-F54.v3), which contains additional insertions and deletions. Structures were parsed with Biopython's `Bio.PDB` module (24), and all inter-residue/inter-atom distances (minimum heavy-atom, $C\alpha$–$C\alpha$) were computed directly from atomic Cartesian coordinates. In all five structures, the antibody is bound to a clade A/E 93TH057 gp120 core rather than to either of the antigens assayed here, CH505TF or SF162. Therefore, the same antibody-specific structural coordinates were used for both the CH505TF and SF162 analyses. These distances should be interpreted as approximate measures of the spatial organization of each paratope in a common gp120-bound state, rather than as antigen-specific measurements of CH505TF- or SF162-bound complexes. Consequently, this analysis does not capture antigen-dependent differences in side-chain orientation, loop conformation, glycan presentation, or quaternary Env structure.

**Simulations of affinity maturation.** To follow the order in which mutations accumulate during maturation, we modeled the process as a sequence of fixation events across the variant space. Every trajectory begins at the germline genotype and ends at the fully mature genotype. Because reversions are not permitted, a trajectory fixes each of the ten mutations once and never revisits a genotype. The order in which mutations fix is set by a transition matrix over genotypes. Let $\phi_d(g)$ denote the binding affinity ($-\log_{10} K_D$) that the best fit Tobit model retained at epistatic order d assigns to genotype g.

We write the genotype $g$ as the set of sites that are mutated, and $e_i$ is the set element of mutated site $i$. Adding the mutation at site $i$ changes affinity by $\Delta_i(g) = \phi_d(g \oplus e_i) - \phi_d(g)$; we treated this change, scaled by a selection strength $\gamma$, as the selection coefficient of the mutation, $s_i(g) = \gamma \cdot \Delta_i(g)$. The probability that a mutation with coefficient $s$ fixes follows Kimura's diffusion result for a new variant in a population of size $N$ (25), $\pi(s) = (1 - e^{-2s})/(1 - e^{-2Ns})$, which approaches $1/N$ as $s$ approaches 0 and rises toward one as $s$ grows.

From a genotype $g$, the chain fixes site $i$ with probability $P(g \to g \oplus e_i) = \pi(s_i(g))/\sum_{j:g_j=0} \pi(s_j(g))$, the fixation probability of that mutation normalized over the sites still available. This is a forward-only walk across a sparse matrix; only the $10 - k$ neighbors that add one mutation are reachable, and the fully mature genotype is absorbing. We evaluated $\pi$ in log space, because at large $\gamma$ the fixation probabilities of strongly deleterious steps underflow double precision; holding these terms in log space keeps them finite and prevents the walk from stalling.

We swept the selection strength $\gamma$ from $10^{-3}$ to 2 to move the dynamics between two regimes: at small $\gamma$ the available mutations fix with near-equal probability (drift), while at large $\gamma$ the mutation offering the steepest affinity gain fixes at each step (see desai-lab.com/hiv-bnabs/mutation_order_explorer). Throughout, we used $N = 1000$. For each value of $\gamma$, and separately for the model retained at each epistatic order, we drew $N_{sim} = 5 \times 10^4$ independent trajectories from the chain. We summarized the ensemble as $f_k(i)$, the fraction of trajectories that fixed mutation $i$ at step $k$. To isolate paths that climb monotonically, we recomputed these fractions after dropping each trajectory from the step at which it first fixed an affinity-lowering mutation, so the retained fraction at step $k$ reflects only trajectories that had gained affinity at every preceding step.

For Figure S24, we modeled affinity maturation as a 10-step walk across the full binding-affinity landscape of $2^{10}$ predicted phenotypes, starting at the inferred germline variant and ending at the inferred mature variant. We weighted each substitution by its fixation probability under the Kimura diffusion result, as before. Beneficial steps take finite fixation weights while deleterious steps take small ones; the reachability weight of the mature genotype is the sum, over all monotonic germline-to-mature paths, of the product of the per-step fixation weights along each path. In the unconstrained analysis, we started every trajectory at germline with no sites fixed in advance and computed the reachability weight to the mature genotype. In the constrained analysis, we forced a chosen intermediate, a set of substitutions treated as already acquired, and re-simulated forward from that intermediate. To represent selection acting on both antigens rather than one, we ran a mixed scenario drawing on the CH505TF and SF162 landscapes together with the acting antigen randomly. We report the mean and standard deviation of the reachability weight across 1000 replicate simulations of this process; the error bars shown for the mixed scenario are those standard deviations.

***Relationship between epistatic variance and maturation trajectories.*** The variance partition weights all genotypes equally, whereas a maturation trajectory visits a sequence of genotypes starting from germline. We therefore asked whether the global share of affinity variance attributable to epistasis predicted either which mutations were acquired or how many steps a trajectory completed before its first affinity decrease (Figure S26). For each of the 12 antibody–antigen pairs in Figure 7, we compared the full latent landscape with two additive approximations. The germline-referenced approximation retained the intercept and single-site terms of the fitted polynomial, so each mutation had its effect on the germline background. The background-averaged approximation retained the intercept and first-order Walsh coefficients, so each mutation had its mean effect across backgrounds (14). The latter comparison removes exactly the interaction orders counted toward the epistatic variance share.

We used the forward-mutation walk described above and calculated stepwise probabilities by exact propagation of its transition probabilities ($N = 1{,}000$, $\gamma = 0.5$). To quantify mutation choice separately from trajectory length, we calculated the distribution of mutation identities at each step conditional on completing that step without an affinity decrease. We compared the full and additive distributions using Jensen–Shannon divergence (26), a symmetric measure that remains finite when a mutation is accessible under only one model. We used base-2 logarithms and averaged the divergence equally over steps with positive retention probability under both models. To quantify trajectory length, we summed each model's retention probabilities over the ten steps to obtain the expected number of steps completed before the first affinity decrease, then took the absolute difference between the two expectations. For each additive approximation, we calculated Spearman's $\rho$ across the 12 complexes between the epistatic share of total latent variance and each trajectory statistic.

***Trajectories with sequence-dependent somatic mutation rates.*** We repeated the Fig. 7 analysis on patient-derived heavy-chain sequences, reverting the ten focal codons to their inferred ancestral states and retaining the assayed amino-acid targets (Figure S27). Each acquisition required a single nucleotide substitution. We used the patient target codon when reachable and otherwise chose the one-base codon encoding the assayed residue closest in nucleotide sequence to the patient codon (e.g., `ATG`→`CTG` for VRC01 M34L). At each genotype, we calculated the relative supply of each available substitution using previously developed sequence-dependent methods (27). We updated the sequence after every fixation, multiplied each recalculated rate by the Fig. 7 fixation probability, and normalized over all available forward substitutions. We retained zero rates from the published model and propagated probabilities exactly to obtain the fraction of trajectories acquiring each substitution at each step without a preceding or concurrent decrease in affinity.

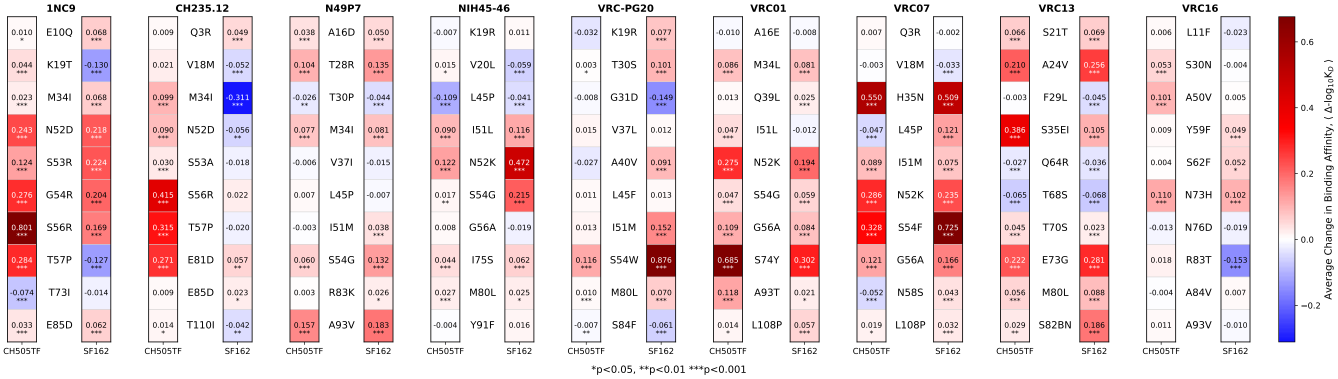


**Fig. S1. Average Change in Binding Affinity Across Nine Libraries.** Significance was assessed with a Wilcoxon signed-rank test on these paired differences; p-values are Benjamini–Hochberg (BH) adjusted p-values accounting for multiple testing correction.

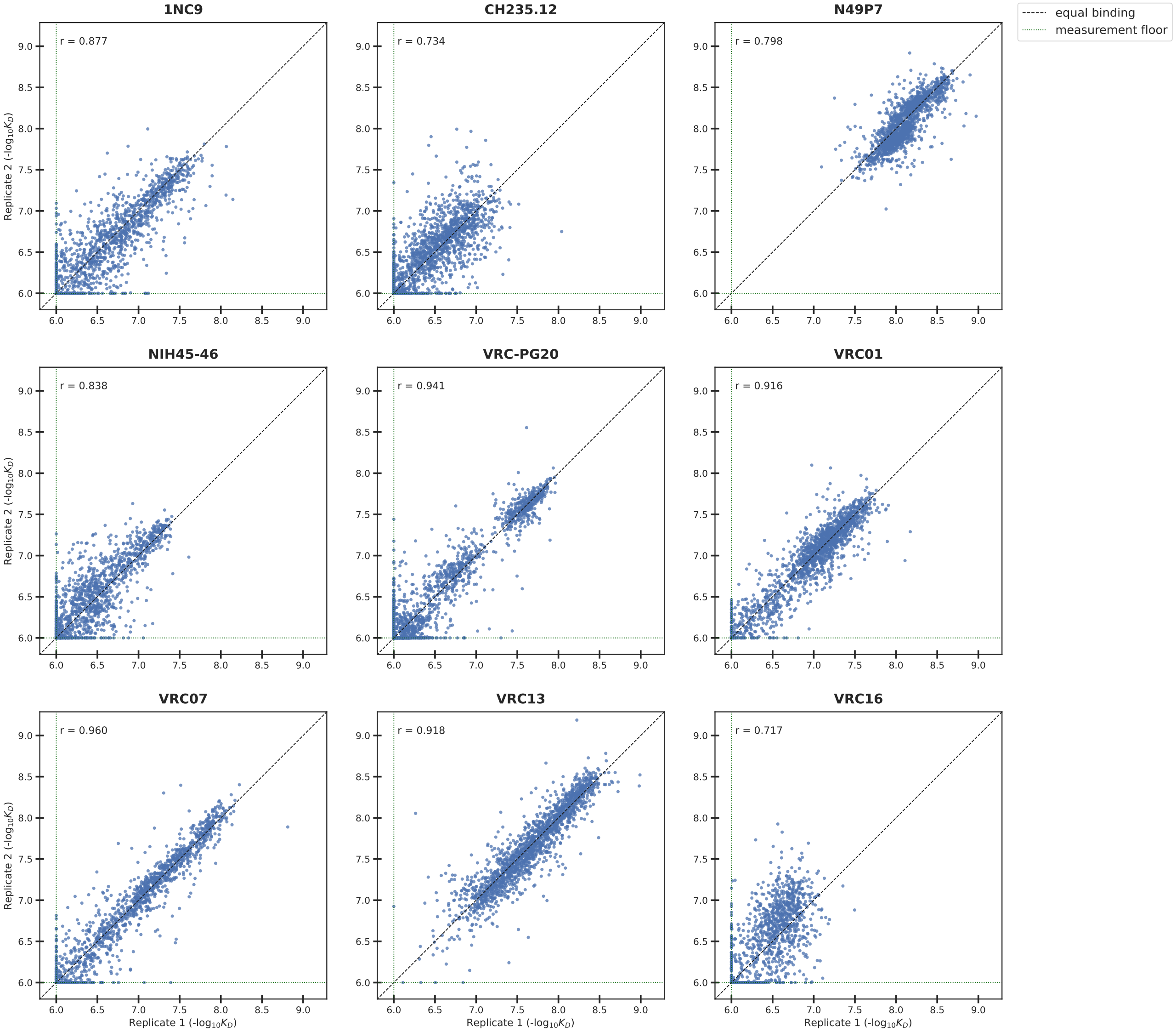


**Fig. S2. Replicate vs. Replicate Plot of Nine Libraries.** Each panel displays genotypes that contain two biological replicates in each library. The Pearson's correlation coefficient is displayed at the top left of each scatter plot. The lower assay threshold of $-\log_{10} \mathrm{K_D}$ is indicated as the green dotted line.

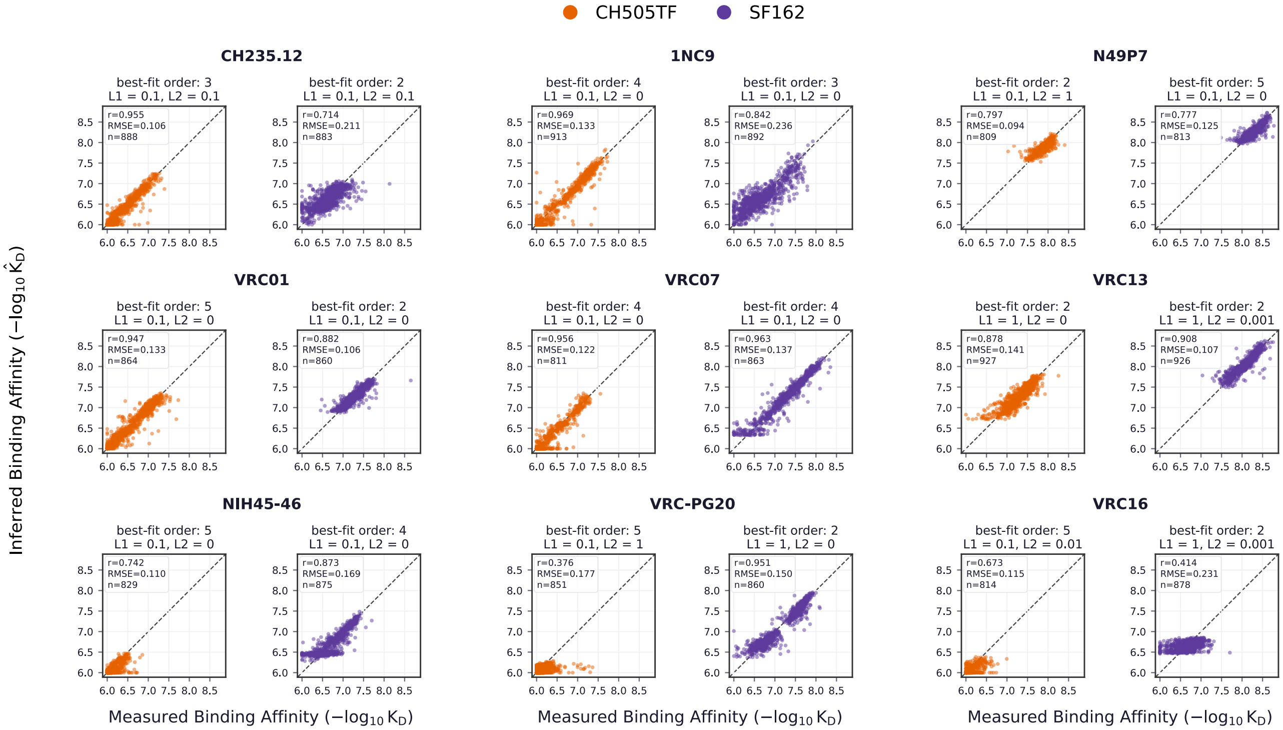


**Fig. S3. The relationship between observed and model-predicted binding affinity.** Each panel plots the predicted phenotype according to the best-fitted Tobit model against the replicate-averaged measurement for every genotype measured in that complex, with binding to CH505TF (orange) on the left and SF162 (purple) on the right for each antibody. Inset values give the Pearson correlation, the root mean squared error, and the number of genotypes measured.

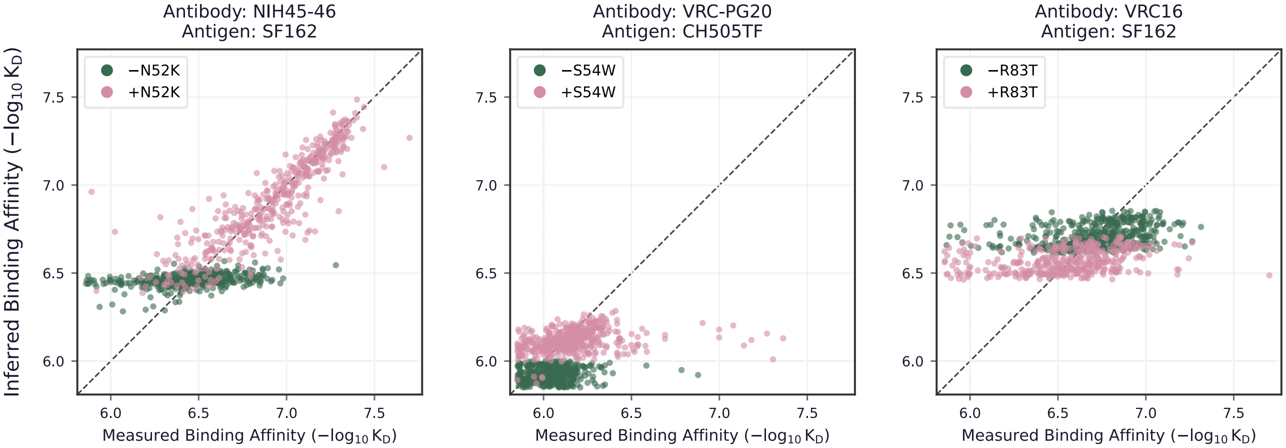


**Fig. S4. Site-Dependent Failure of Model Fit in the Three Excluded Antibodies.** Each panel plots observed against predicted binding affinity for one complex, colored by the residue at the site driving the failure: NIH45-46 against SF162 at N52K, VRC-PG20 against CH505TF at S54W, and VRC16 against SF162 at R83T. Germline (green) and mutant (pink) genotypes separate into distinct groups that the model predicts with a common set of coefficients, resulting in predictions collapsing toward a range narrower than the range spanned by the measurements.

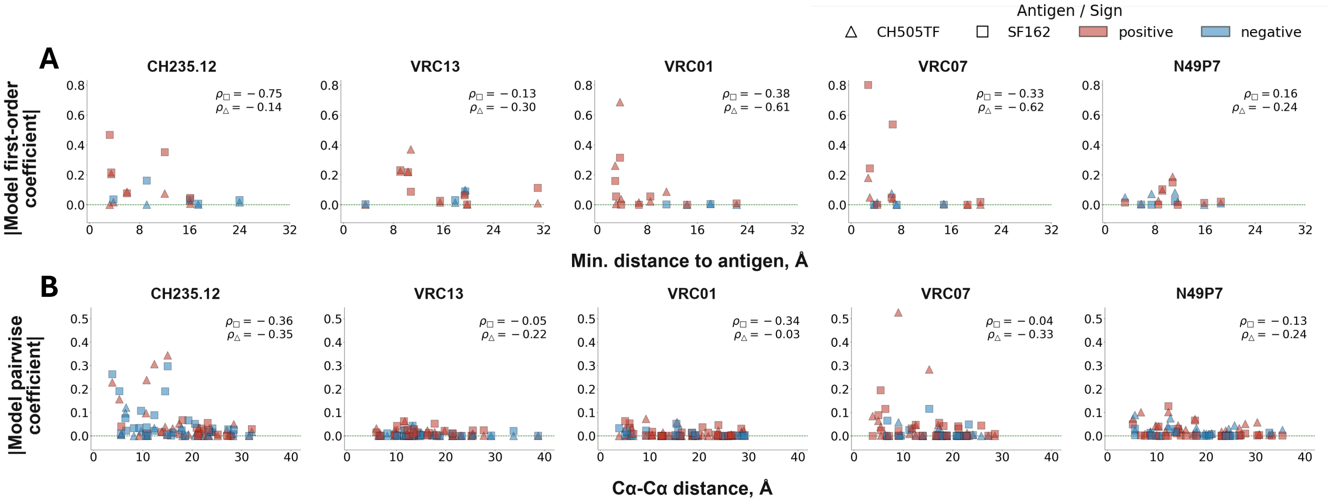


**Fig. S5. Relationships between binding affinity and structural distances.** (**A**) First-order coefficients from the fitted censored regression models plotted against the minimum heavy-atom distance between each mutated residue and the antigen (Å) for five antibodies with available somatic Fab–gp120 co-crystal structures. Distances were calculated using antibody–93TH057 gp120 core co-crystal structures as a common structural reference for both antigens. Point shapes distinguish antigens (SF162: square; CH505TF: triangle), and colors indicate coefficient sign (red, positive; blue, negative). Axis limits are shared across antibodies. Spearman's correlation coefficients are reported separately for SF162 ($\rho_{\square}$) and CH505TF ($\rho_{\triangle}$). (**B**) Pairwise coefficients from the fitted censored regression models plotted against the C$\alpha$–C$\alpha$ distance (Å) between mutated residues for the same five antibodies. Point shapes, colors, shared axis limits, and correlation annotations are as described in (**A**). No correlation remained significant after Benjamini–Hochberg correction ($q > 0.05$ for all comparisons; Table S1).

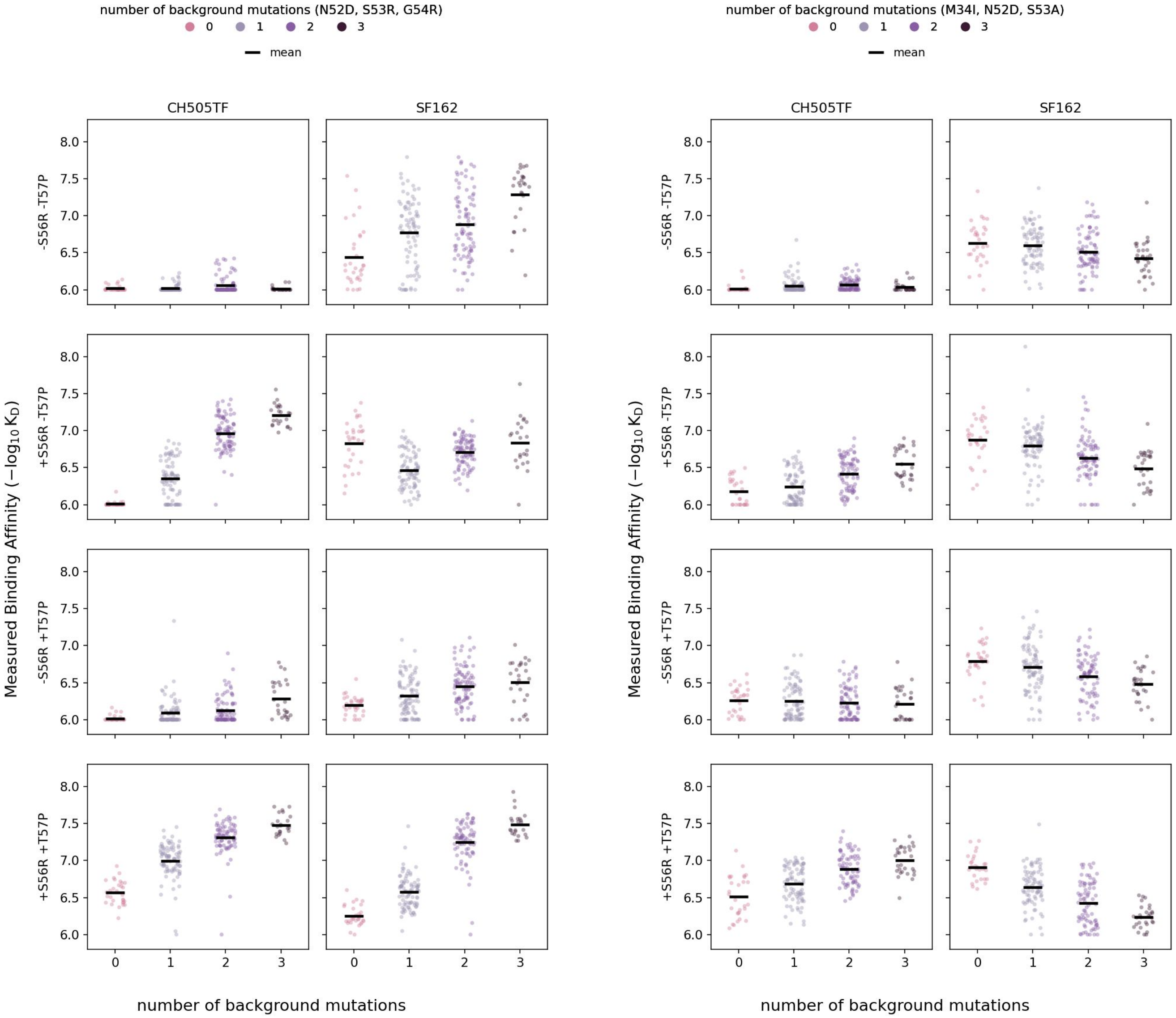



**Fig. S6. S56R and T57P-dependent maturation of 1NC9 and CH235.12.** Here we show how binding affinity to both antigens changes as a function of beneficial mutations and the state of S56R and T57P for both (**A**) 1NC9 and (**B**) CH235.12. Each point represents a genotype, and the black lines represent the median binding affinity.

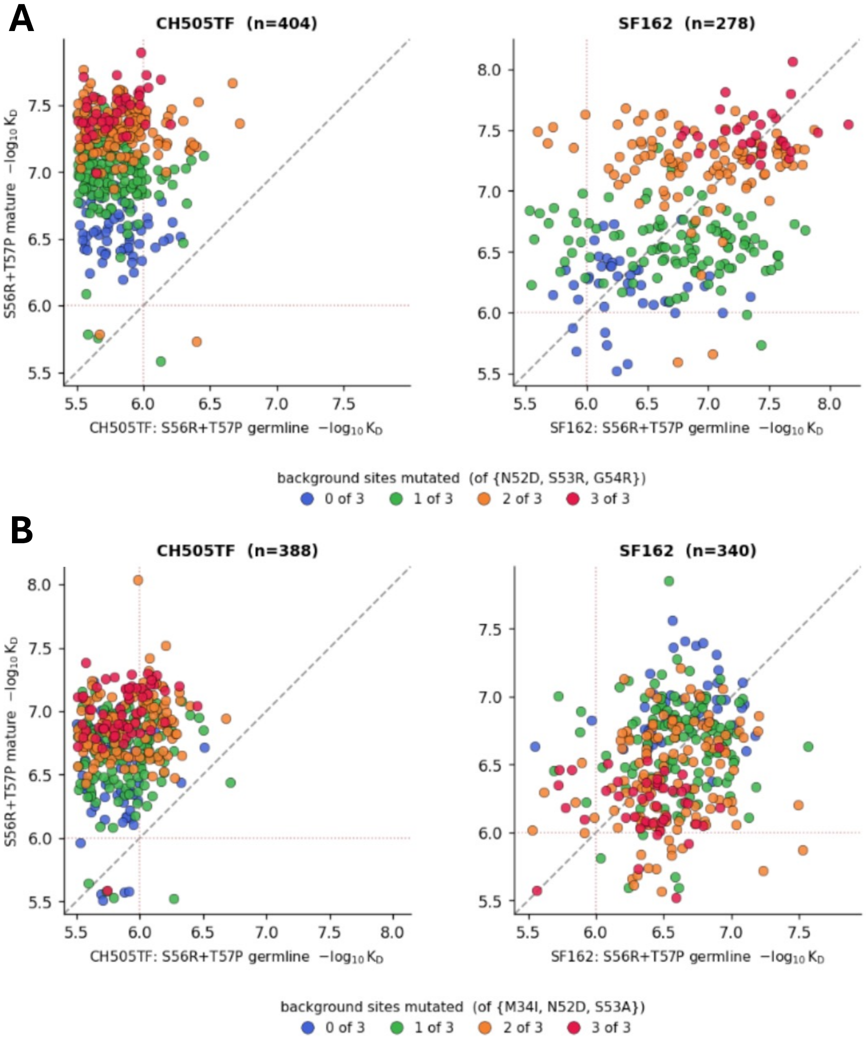


**Fig. S7. Matched-background effects of the S56R and T57P double mutation.** (**A**) 1NC9, (**B**) CH235.12. Each point represents a pair of genotypes, where the x-axis represents the binding affinity without S56R and T57P, whereas the y-axis represents the same genotype except that now it has both S56R and T57P. Colors represent the number of beneficial mutations.

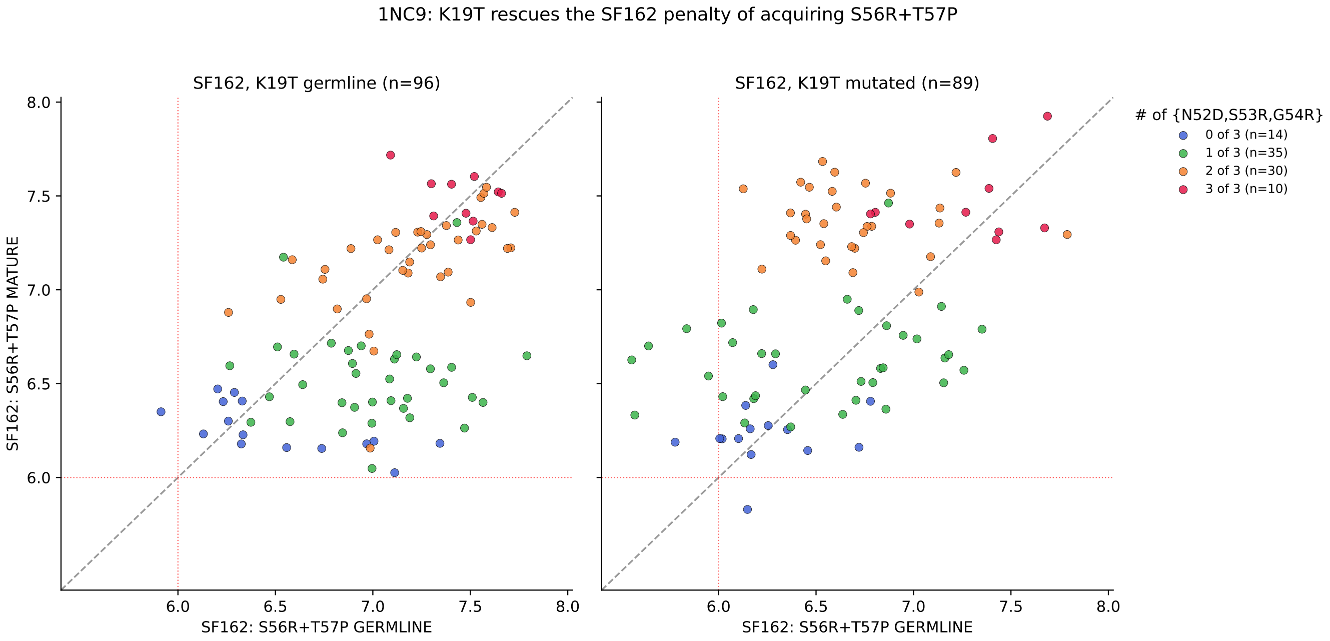



**Fig. S8. K19T helps to rescue the SF162 affinity penalty of acquiring S56R+T57P in 1NC9.** Each point is one matched background: a pair of 1NC9 genotypes identical at every site except S56R and T57P, plotted as that background's SF162 binding affinity with both sites germline ($x$) against its affinity with both sites mutated ($y$). Points below the dashed $y = x$ diagonal are backgrounds in which acquiring S56R+T57P is deleterious. Backgrounds are split by K19T state: K19T germline (left, $n = 96$) and K19T mutant (right, $n = 89$). Point color denotes how many of the three remaining CDR2 sites (N52D, S53R, G54R) are mutated. Dotted red lines mark the assay floor ($-\log_{10} K_D = 6$); floor-censored measurements are jittered into a narrow band below the floor so that overlapping points remain distinguishable. With K19T germline, 70% of backgrounds fall below the diagonal (mean shift $-0.23$), whereas with K19T mutant only 31% do (mean shift $+0.27$). The reversal is largest for backgrounds already carrying two of the three other CDR2 mutations, where the mean shift moves from $-0.05$ to $+0.68$.

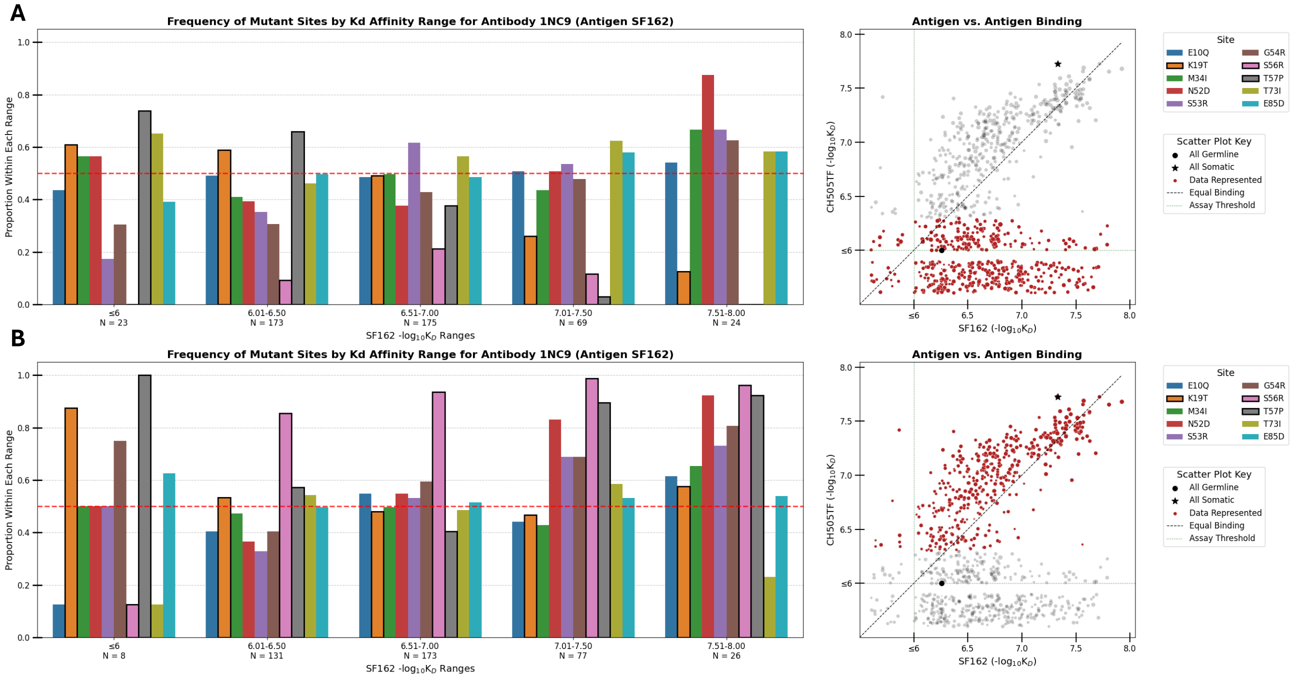



**Fig. S9. Frequency of mutations across binding affinity bins in 1NC9.** Here we show how frequent different mutations are in 1NC9 as the SF162 binding affinity increases. We show this for both arms of the 1NC9 binding distribution–(**A**) where only SF162 binding affinity increases, and (**B**) where binding affinity to both antigens can increase. Note that S56R and T57P frequency decreases as a function of SF162 binding affinity in (**A**), but increases in (**B**).

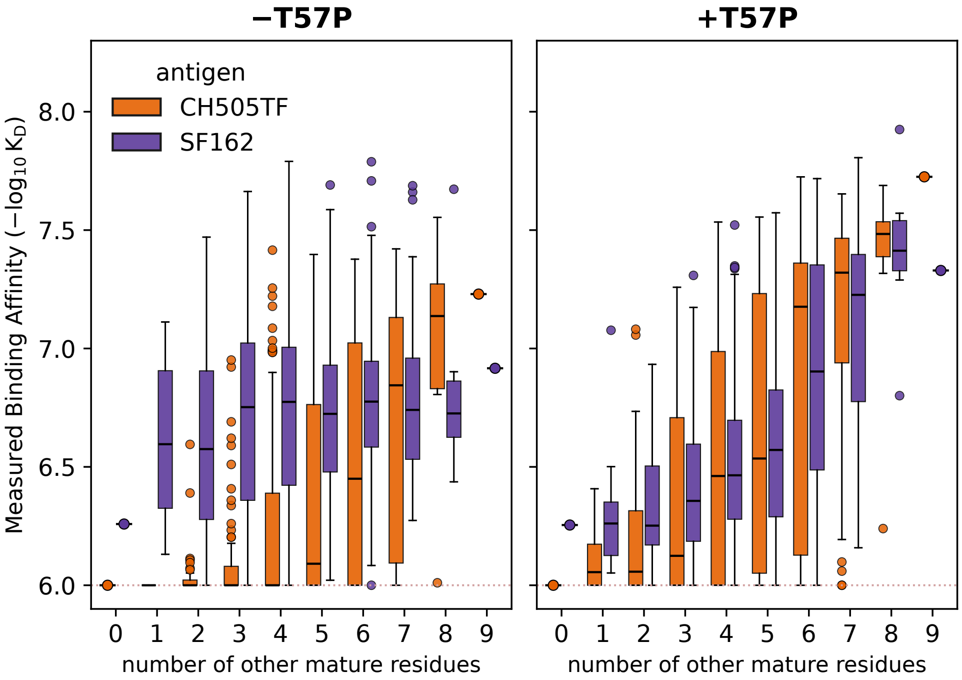


**Fig. S10. Binding Affinity by Mature-State Residue Count $\pm$ T57P (1NC9).** Binding affinity as a function of the number of mature-state residues at the nine selected sites of 1NC9 other than position 57. Box plots show distributions for CH505TF (orange) and SF162 (purple), separately for genotypes lacking T57P (left) or carrying T57P (right).

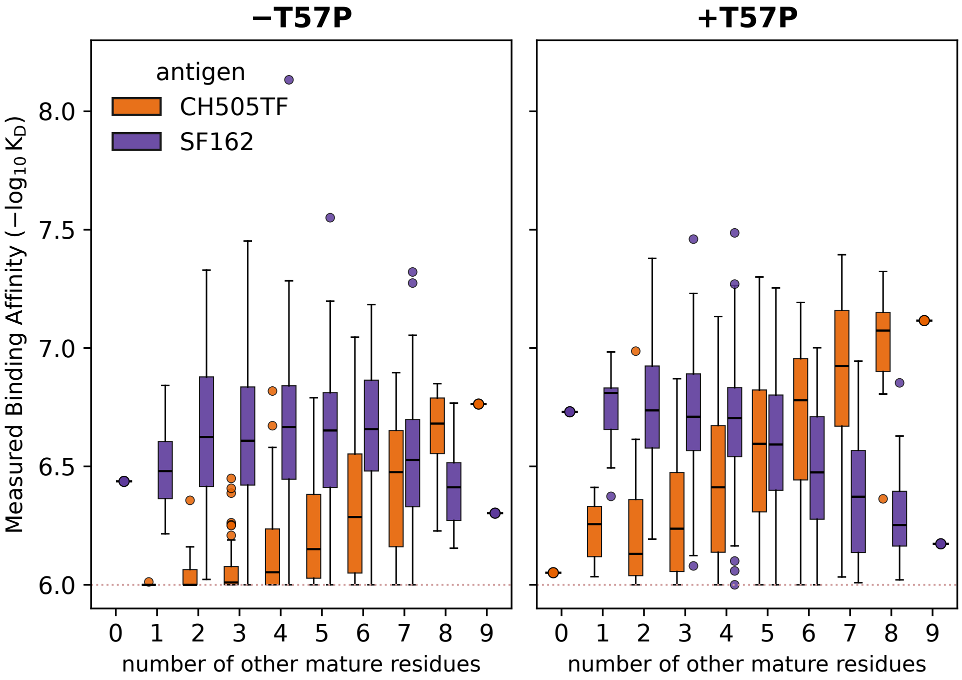


**Fig. S11. Binding Affinity by Mature-State Residue Count $\pm$ T57P (CH235.12).** Binding affinity as a function of the number of mature-state residues at the nine selected sites of CH235.12 other than position 57. Box plots show distributions for CH505TF (orange) and SF162 (purple), separately for genotypes lacking T57P (left) or carrying T57P (right).

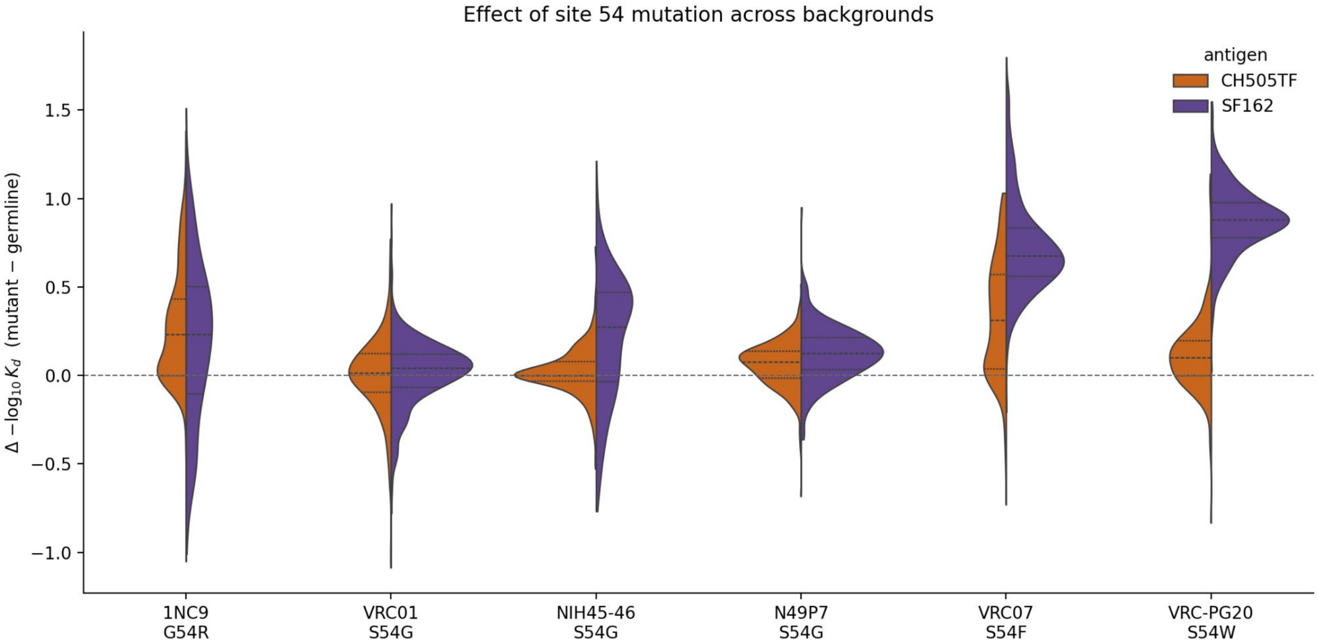


**Fig. S12. Effect of site 54 mutations across backgrounds.** We show the distribution of effects of site 54 mutations for all relevant bnAb backgrounds. The distribution is across all possible pairs of genotypes across all backgrounds, where the effect is calculated by subtracting the $-\log_{10} K_D$ of the genotype without the site 54 mutation from the genotype with the site 54 mutation. We see that typically, site 54 mutations have a positive effect. The middle line is the median, and the two flanking lines represent the 25th and 75th percentiles.

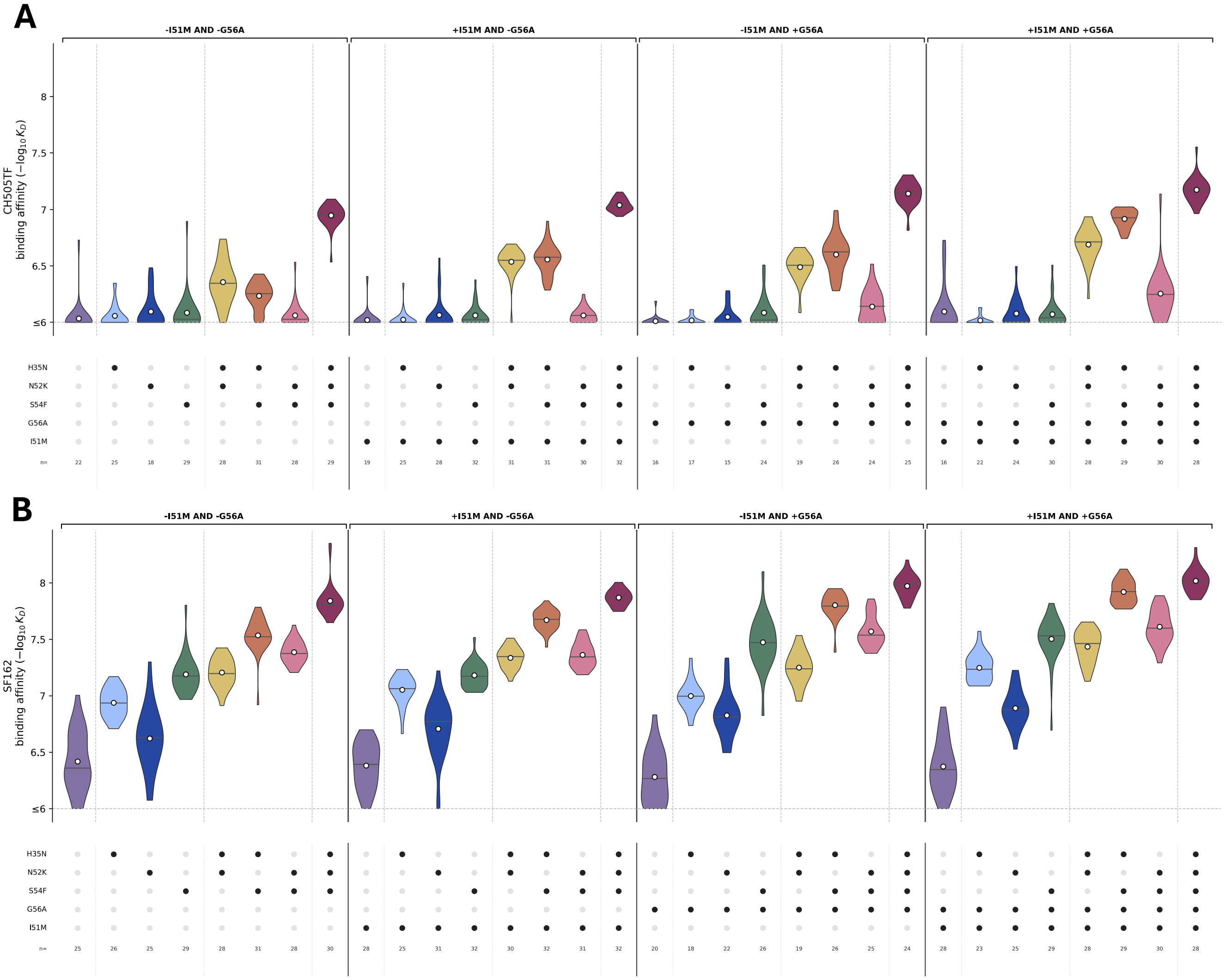


**Fig. S13. Antigen-specific effects of G56A and I51M on the VRC07 H35N–N52K–S54F combinatorial landscape** Binding affinity, reported as $-\log_{10} K_D$, is shown for the eight combinatorial states of H35N, N52K, and S54F under four fixed I51M/G56A backgrounds: both germline, I51M alone, G56A alone, or both mutations present. Mutation matrices beneath the violins denote the substitutions present in each genotype class, and white points indicate group means.

**(A) CH505TF:** Across all four modifier backgrounds, the H35N+N52K+S54F genotype remains the highest-affinity focal state. However, G56A changes the affinity of specific intermediate genotypes. The N52K+S54F state remains near the binding floor when G56A is germline, including when I51M is present alone. Introducing G56A raises the affinity of this intermediate, with the largest increase observed when G56A and I51M are both present. Thus, G56A elevates the N52K+S54F genotype in a manner that I51M alone does not reproduce, while the complete H35N+N52K+S54F state remains consistently favored.

**(B) SF162:** The H35N+N52K+S54F genotype again remains the highest-affinity focal state across all four modifier backgrounds, with little change in its rank relative to the other focal combinations. In contrast, G56A changes the relative ordering of two alternative intermediate states. When G56A is germline, the H35N+N52K genotype lacking S54F is similar to or higher in affinity than the S54F-containing genotype lacking H35N and N52K. When G56A is present, this ordering reverses, and the S54F-containing state exceeds the corresponding H35N+N52K state under the same fixed I51M/G56A background. I51M alters the magnitude of the separation but does not appear to determine its direction. Together, the two panels show that the modifier mutations alter VRC07 maturation differently across antigens. On CH505TF, G56A raises the affinity of the N52K+S54F intermediate, whereas on SF162 it primarily redirects the relative favorability of alternative intermediate routes without changing the identity of the highest-affinity H35N+N52K+S54F focal genotype.

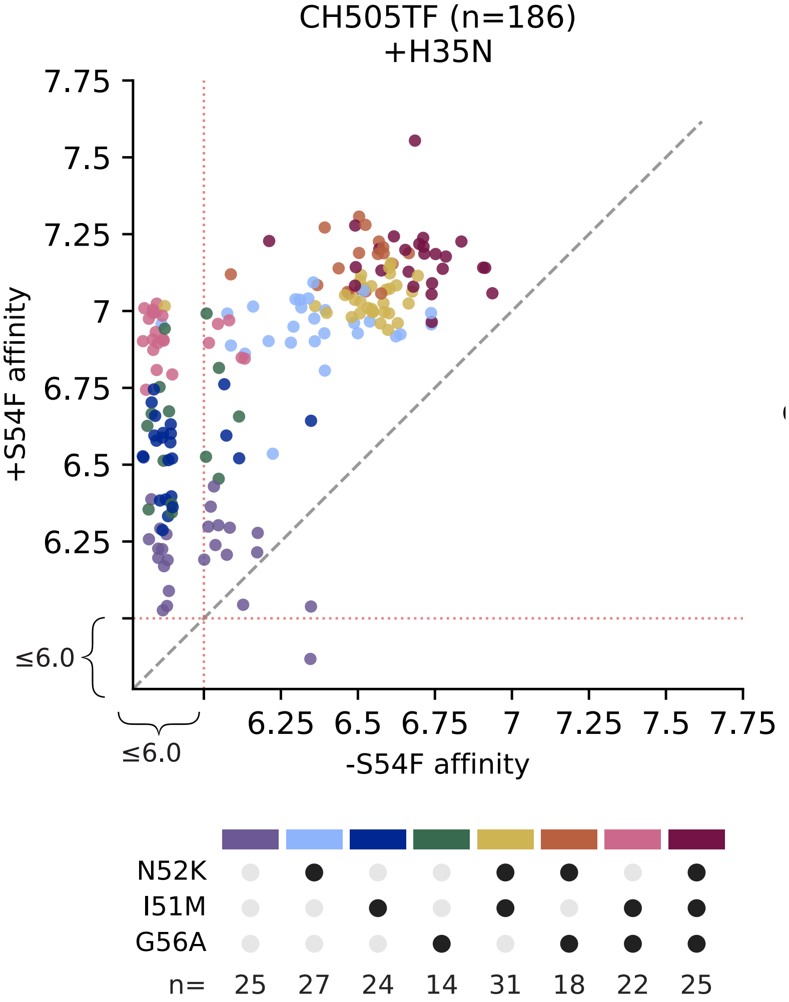


**Fig. S14. The marginal affinity gain from +S54F decreases as the affinity of the -S54F VRC07 background increases on CH505TF.** Each point represents a matched pair of genotypes differing only at S54F, restricted to H35N-mutant backgrounds. Binding affinity of -S54F backgrounds are shown on the x-axis, and affinity after S54F is introduced into the otherwise identical genotype shown on the y-axis. The dashed diagonal denotes no effect of S54F; points above the diagonal indicate increased affinity after S54F acquisition. Colors denote the joint N52K/I51M/G56A background, and the mutation matrix below the plot identifies the substitutions present in each group. +S54F improves binding across most backgrounds, but the vertical displacement above the diagonal is greatest for lower-affinity starting genotypes and becomes smaller as -S54F affinity increases. Modifier-rich backgrounds, particularly those containing N52K, I51M, and/or G56A, tend to begin at higher affinity and therefore show a smaller remaining marginal gain from +S54F. This pattern is consistent with diminishing returns or an affinity ceiling: +S54F remains beneficial after H35N acquisition, but its incremental contribution depends on how much affinity has already been conferred/generated by the surrounding genotype.

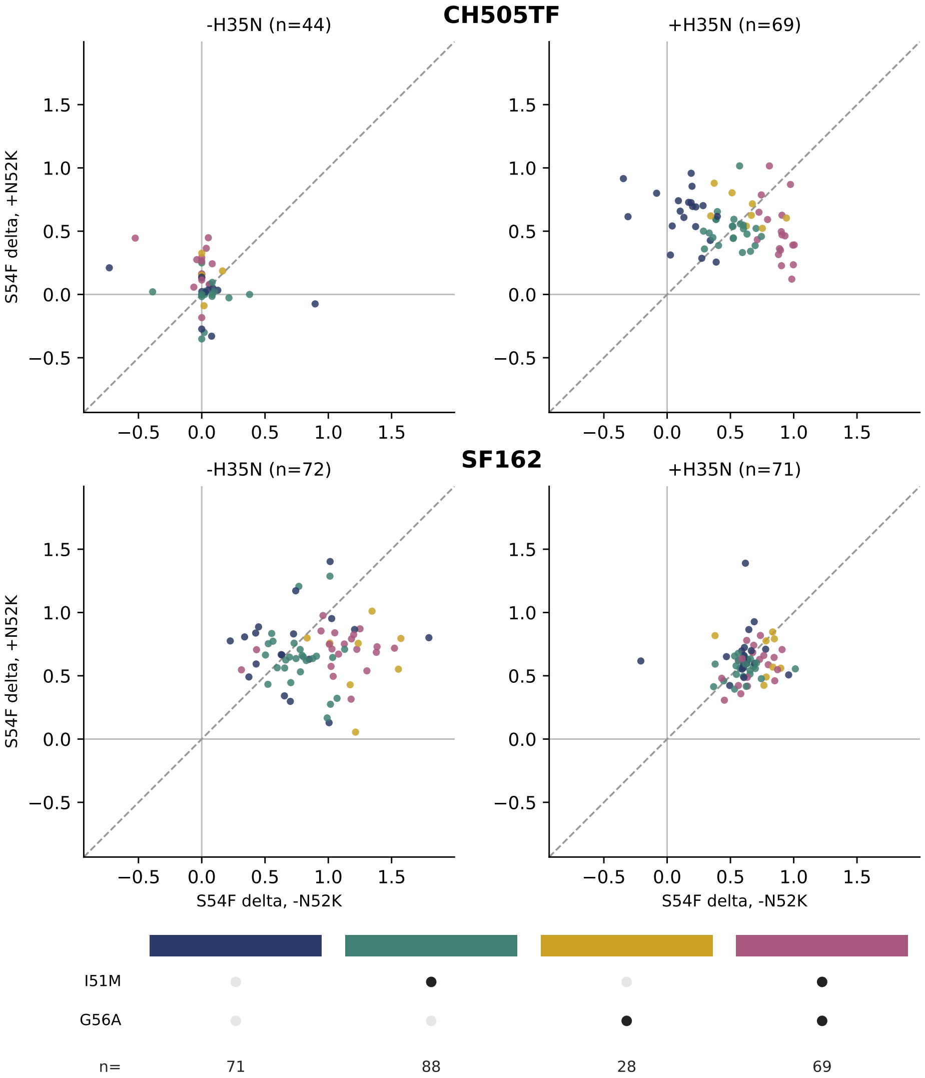


**Fig. S15. H35N and antigen identity determine how N52K modifies the marginal effect of S54F in VRC07.** Each point represents a matched genetic background for which the effect of S54F could be calculated with -N52K and +N52K corresponding variants. The x-axis shows the matched-pair S54F effect when N52K is absent, and the y-axis shows the S54F effect in the corresponding N52K-mutant background. The dashed diagonal denotes an unchanged S54F effect after acquisition of N52K; points above the diagonal indicate that +N52K increases the marginal contribution of +S54F, whereas points below the diagonal indicate attenuation. Panels are separated by antigen and H35N state, and colors denote the I51M/G56A background. On CH505TF, +S54F has little consistent effect with -H35N, regardless of N52K state. After +H35N acquisition, +S54F becomes broadly beneficial but the effect of N52K separates according to the I51M/G56A background. In the CH505TF +H35N panel, backgrounds lacking one or both modifiers frequently lie above or near the diagonal, whereas backgrounds containing both I51M and G56A, shown in pink, are concentrated predominantly below the diagonal. Thus, once +H35N is present, N52K tends to enhance or preserve the S54F effect in the neither-, I51M-only-, and G56A-only backgrounds, but reduces the +S54F effect when I51M and G56A are jointly present. This distinct color stratification is not comparably evident in the other panels. On SF162, +S54F is beneficial across a broader range of backgrounds, but points from the four I51M/G56A states overlap substantially and show no similarly discrete separation of the double-mutant background. These data therefore localize the strongest modifier-dependent attenuation of the N52K:S54F relationship to the CH505TF H35-mutant state. These data identify the strong +N52K-dependent increase in +S54F activity as a primarily +H35N-dependent and CH505TF-specific feature.

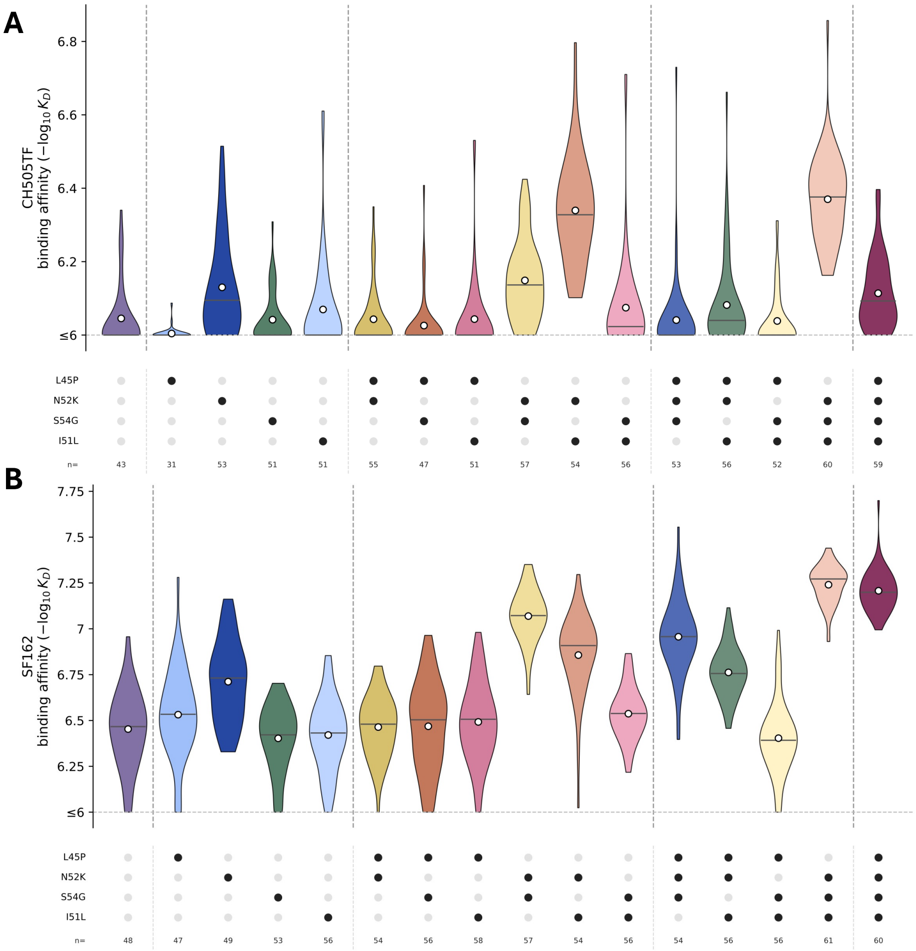



**Fig. S16. Antigen-dependent modulation of the NIH45-46 L45P–N52K incompatibility by S54G and I51L.** Binding affinity, reported as $-\log_{10} K_D$, is shown for all 16 combinations of L45P, N52K, S54G, and I51L. Mutation matrices beneath the violins indicate the substitutions present in each genotype class, white points denote group means, and $n$ values report the number of measured genotypes contributing to each distribution.

**(A) CH505TF.** N52K-containing genotypes generally show higher affinity than their corresponding N52K-germline states, but addition of L45P reduces this gain across the S54G/I51L backgrounds. The penalty remains evident even in genotypes containing N52K, S54G, and I51L, which bind more strongly without L45P than in the corresponding four-mutation state. Thus, neither S54G nor I51L consistently removes the L45P-associated penalty on CH505TF, indicating a persistent framework–CDR incompatibility.

**(B) SF162.** L45P similarly reduces the affinity of N52K-containing genotypes, but the magnitude of this penalty varies across S54G/I51L backgrounds. The separation between matched L45P-negative and L45P-positive N52K-containing states narrows when either modifier is present and is smallest when S54G and I51L are both present. The visual reduction is at least as apparent in I51L-containing backgrounds as in S54G-only backgrounds, consistent with I51L being an important modifier of the L45P:N52K interaction. The combined S54G+I51L state produces the strongest attenuation, although the corresponding L45P-containing genotype remains slightly lower in affinity than the L45P-negative state.

Together, these panels show that the L45P:N52K incompatibility is retained across both antigens but is more resistant to compensation on CH505TF. On SF162, S54G and I51L partially reduce the penalty, with the greatest attenuation observed when both modifiers are present.

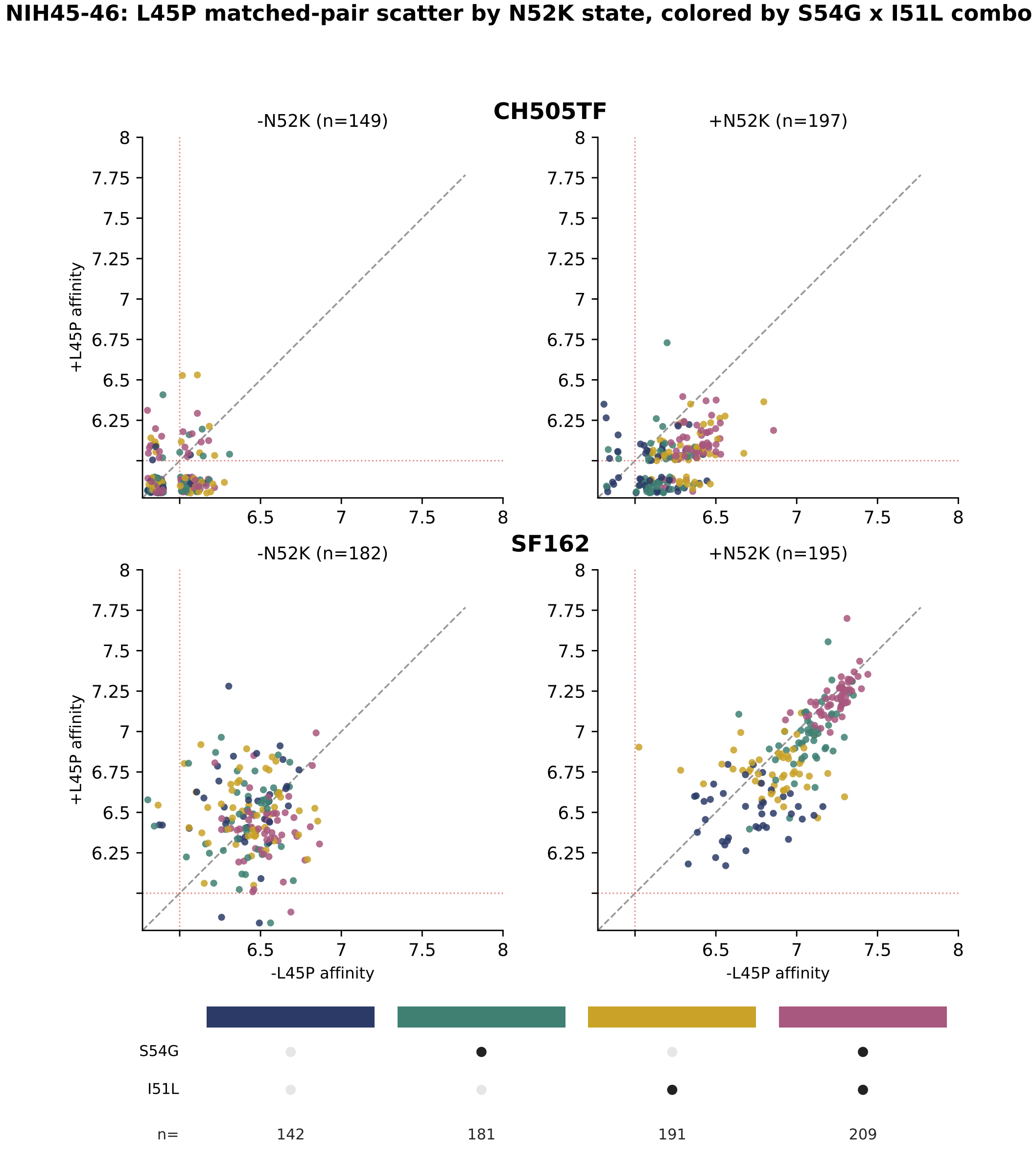



**Fig. S17. N52K exposes an L45P-associated affinity penalty in NIH45-46, while S54G and I51L alter the magnitude of this effect on SF162.** Each point represents an exactly matched pair of genotypes differing only at L45P, with binding affinity of the $-$L45P genotype on the x-axis and affinity of the corresponding $+$L45P genotype on the y-axis. The dashed diagonal denotes equal affinity before and after acquisition of L45P. Panels are stratified by antigen and N52K state, while colors denote the joint S54G/I51L background.

In $-$N52K backgrounds, L45P produces no strong or consistent displacement from the diagonal. On CH505TF, many measurements remain concentrated near the assay floor, whereas the SF162 points are more broadly distributed but overlap substantially across modifier classes. In $+$N52K backgrounds, points shift more clearly below the diagonal, indicating that acquisition of L45P generally reduces affinity after N52K is present. This displacement is especially evident on CH505TF, where the L45P-associated penalty persists across the four S54G/I51L backgrounds.

On SF162, the magnitude of the below-diagonal displacement varies across modifier states. The largest apparent penalty occurs when both S54G and I51L are absent, whereas the displacement is reduced when either modifier is present and is smallest when S54G and I51L are both present. Thus, N52K exposes the principal L45P-associated affinity cost, while S54G and I51L modulate the severity of this cost in an antigen-dependent manner.

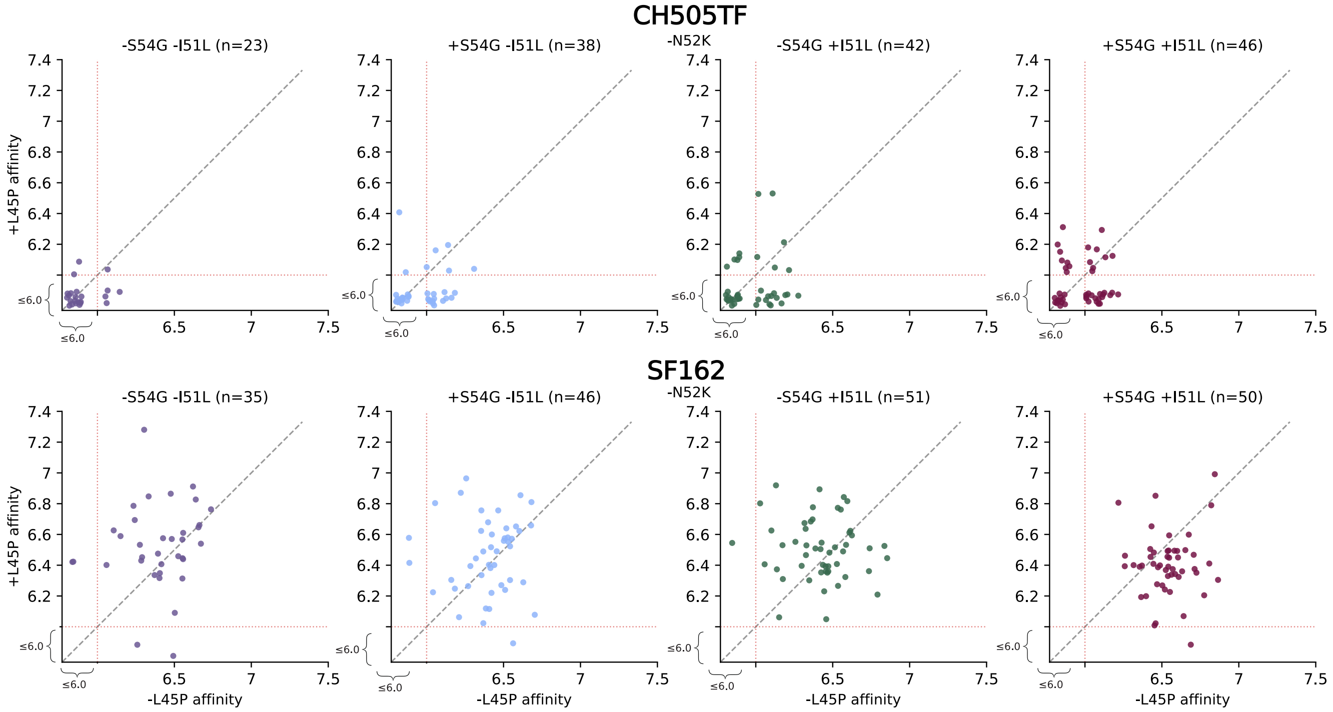


**Fig. S18. L45P has no consistent independent effect across S54G/I51L backgrounds when N52K is germline.** Each point represents a matched pair of NIH45-46 genotypes differing only at L45P, with binding affinity of the $-$L45P genotype on the x-axis and affinity of the corresponding $+$L45P genotype on the y-axis. Rows separate CH505TF and SF162, while columns resolve the four joint S54G/I51L backgrounds. The dashed diagonal denotes equal affinity before and after L45P acquisition, and the dotted lines indicate the assay floor. With N52K held germline, CH505TF measurements remain concentrated near the binding floor across all four modifier states. SF162 measurements span a broader affinity range, but no S54G/I51L background shows a uniform displacement from the line of equality or a reproducible reversal of the L45P effect. These data indicate that S54G and I51L do not substantially alter the independent contribution of L45P in the absence of N52K. The modifier-dependent patterns observed elsewhere therefore reflect modulation of the L45P:N52K interaction rather than rescue of a general L45P main effect.

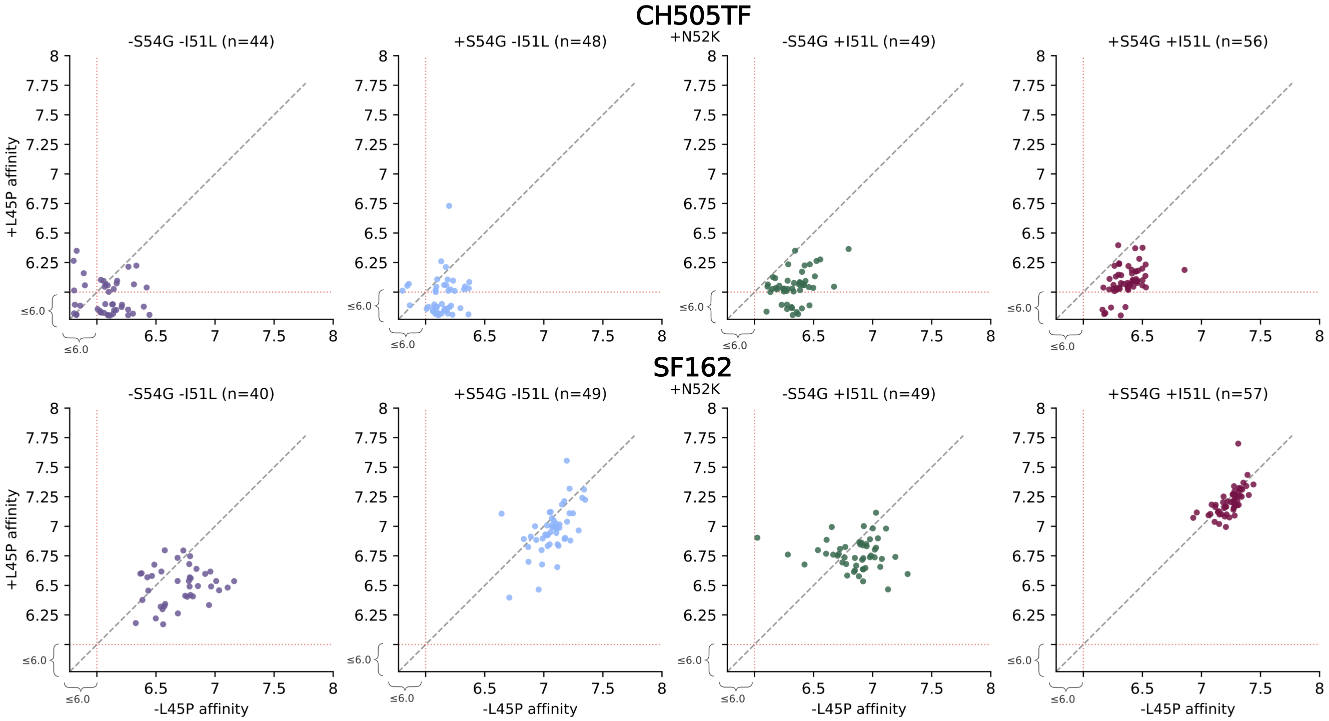



**Fig. S19. S54G and I51L partially reduce the L45P penalty in N52K-mutant NIH45-46 backgrounds, with the strongest attenuation on SF162 when both modifiers are present.** Each point represents a matched pair of genotypes differing only at L45P, with binding affinity of the −L45P genotype on the x-axis and affinity of the corresponding +L45P genotype on the y-axis. Rows separate CH505TF and SF162, while columns resolve the four joint S54G/I51L backgrounds. The dashed diagonal denotes equal affinity before and after L45P acquisition; points below the diagonal indicate reduced affinity following acquisition of L45P. With N52K held mutant, L45P remains deleterious across CH505TF backgrounds, indicating that neither S54G nor I51L provides a consistent rescue on this antigen. On SF162, the average L45P penalty is reduced by S54G and by I51L individually and is smallest when both mutations are present. The S54G+I51L background therefore produces the strongest attenuation of the L45P:N52K penalty, although the residual mean effect remains slightly negative. These data support partial, antigen-dependent compensation rather than complete reversal of the L45P-associated affinity cost.

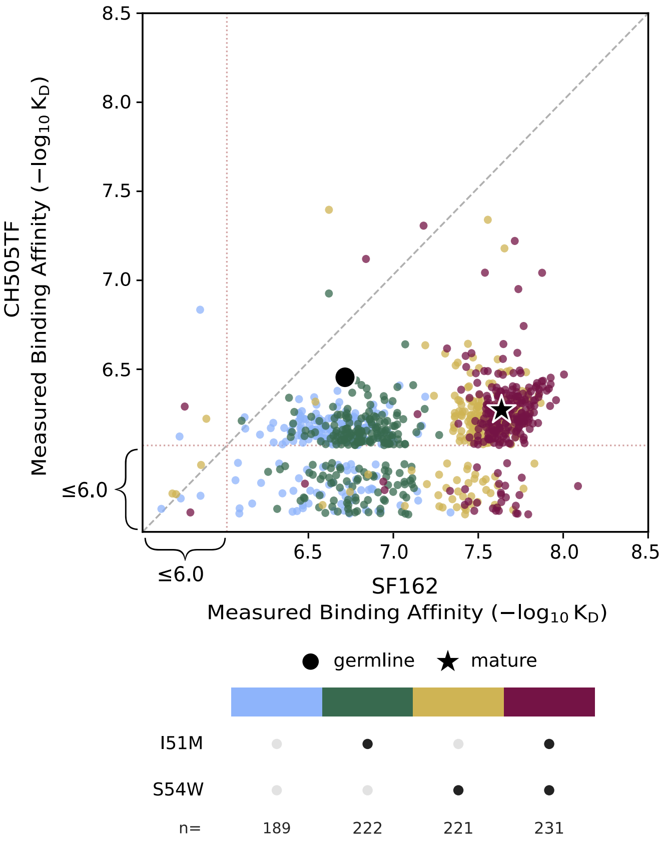


**Fig. S20. VRC-PG20 Antigen-Antigen Binding Landscape by I51M and S54W.** Replicate-averaged binding affinity ($-\log_{10} \mathrm{K_D}$) for VRC-PG20 variants plotted on CH505TF vs. SF162 axes, colored by state of I51M and S54W.

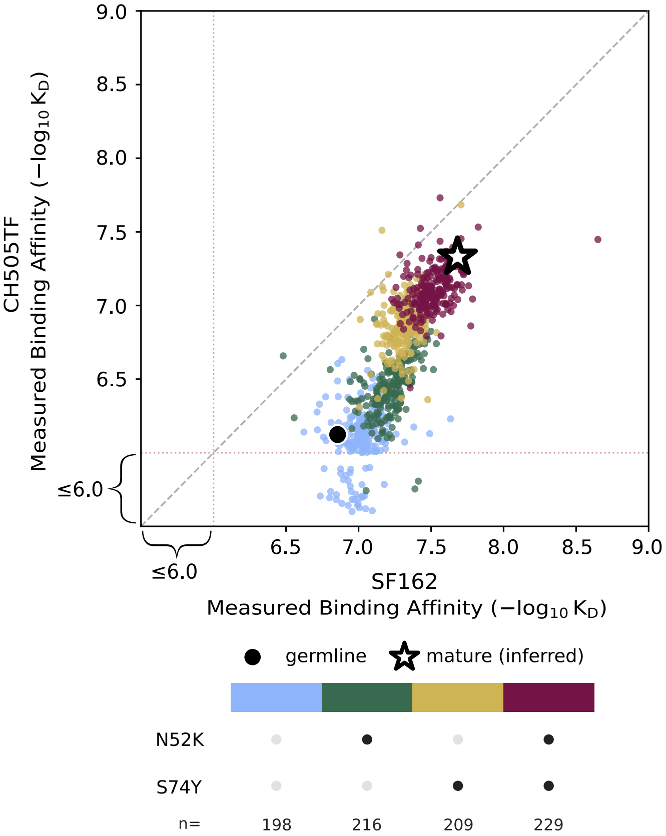


**Fig. S21. VRC01 Antigen-Antigen Binding Landscape by N52K and S74Y.** Replicate-averaged binding affinity ($-\log_{10} \mathrm{K_D}$) for VRC01 variants plotted on CH505TF vs. SF162 axes, colored by state of N52K and S74Y. The filled circle marks the germline genotype. The hollow star marks the mature genotype, which is inferred rather than measured because the fully mature variant was not captured in the assay. Dotted lines mark the assay detection floor at 6.0, and censored genotypes are drawn in the bracketed bands beyond it.

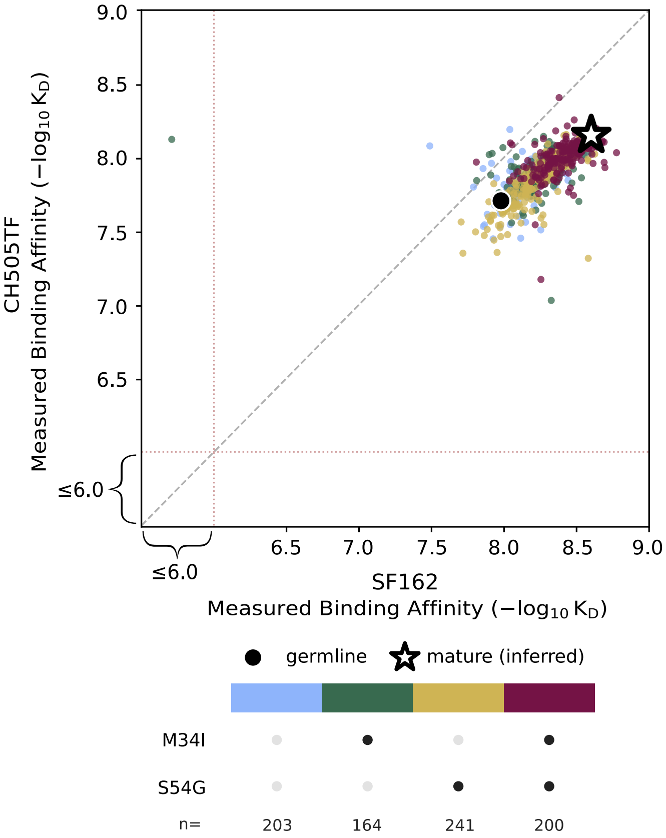


**Fig. S22. N49P7 Antigen-Antigen Binding Landscape by M34I and S54G.** Replicate-averaged binding affinity ($-\log_{10} \mathrm{K_D}$) for N49P7 variants plotted on CH505TF vs. SF162 axes, colored by state of M34I and S54G. The filled circle marks the germline genotype. The hollow star marks the mature genotype, which is inferred rather than measured because the fully mature variant was not captured in the assay.

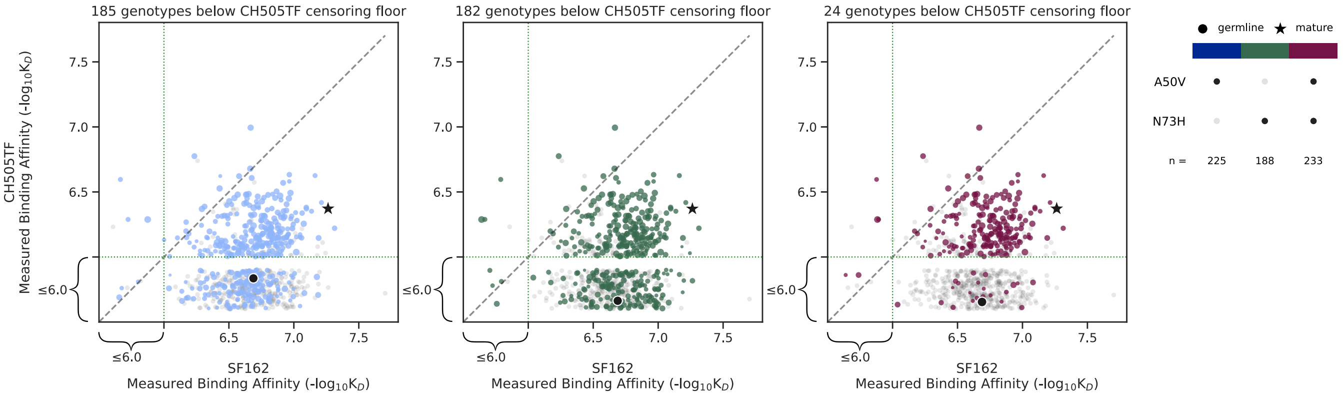


**Fig. S23. A50V and N73H together exhibit a strong synergistic effect on VRC16's affinity against CH505TF**. Antigen vs. antigen binding affinity graph in units of $(-\log_{10} \mathrm{K_D})$ where each plot is shaded by data points that contain the mutations indicated by its color in the right-most legend. The combined effect of A50V and N73H pushes nearly all above the measurement floor of $-\log_{10} K_D$ = 6.0. Measurements that were pinned to the assay threshold for either antigen are randomly jittered below the threshold for improving visual clarity.

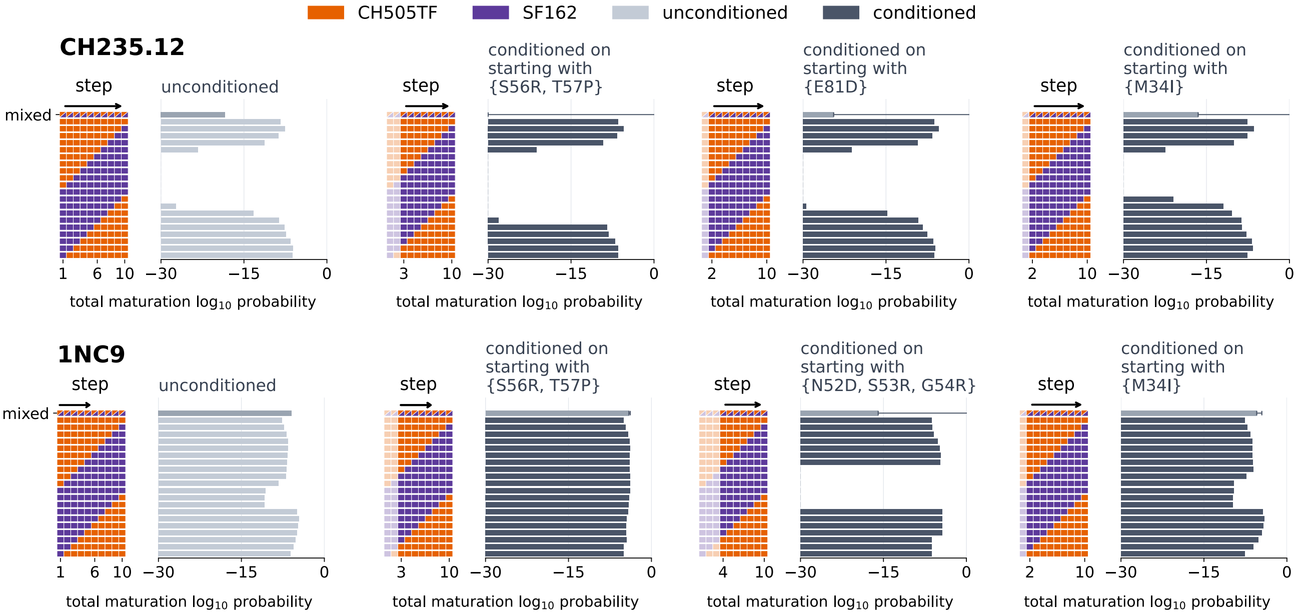


**Fig. S24. Accessibility of evolutionary trajectories conditioned on starting with selected mutations.** Relative accessibility of the fully mature state at the ten selected sites under different antigen-selection schedules for CH235.12 (top) and 1NC9 (bottom). Each row of the colored grids specifies the selecting antigen at successive acquisition steps: CH505TF (orange), SF162 (purple), or a mixed schedule in which the antigen is chosen randomly at each step. Horizontal bars show log maturation weights, calculated by summing products of fixation weights over affinity-increasing paths (Supplementary Methods). Unconditioned simulations start with all ten sites in their inferred germline states (light gray). Conditioned simulations start with the indicated substitutions already present (dark gray): S56R and T57P, E81D, or M34I for CH235.12; and S56R and T57P, N52D/S53R/G54R, or M34I for 1NC9. Faded grid positions denote substitutions treated as already acquired, and arrows indicate the subsequent steps included in each calculation. Error bars for mixed schedules indicate standard deviations across 1,000 realizations. Conditioned weights describe subsequent maturation and exclude the cost of acquiring the specified intermediate. Starting with S56R and T57P reduces differences among antigen schedules in 1NC9, whereas pronounced differences remain in CH235.12.

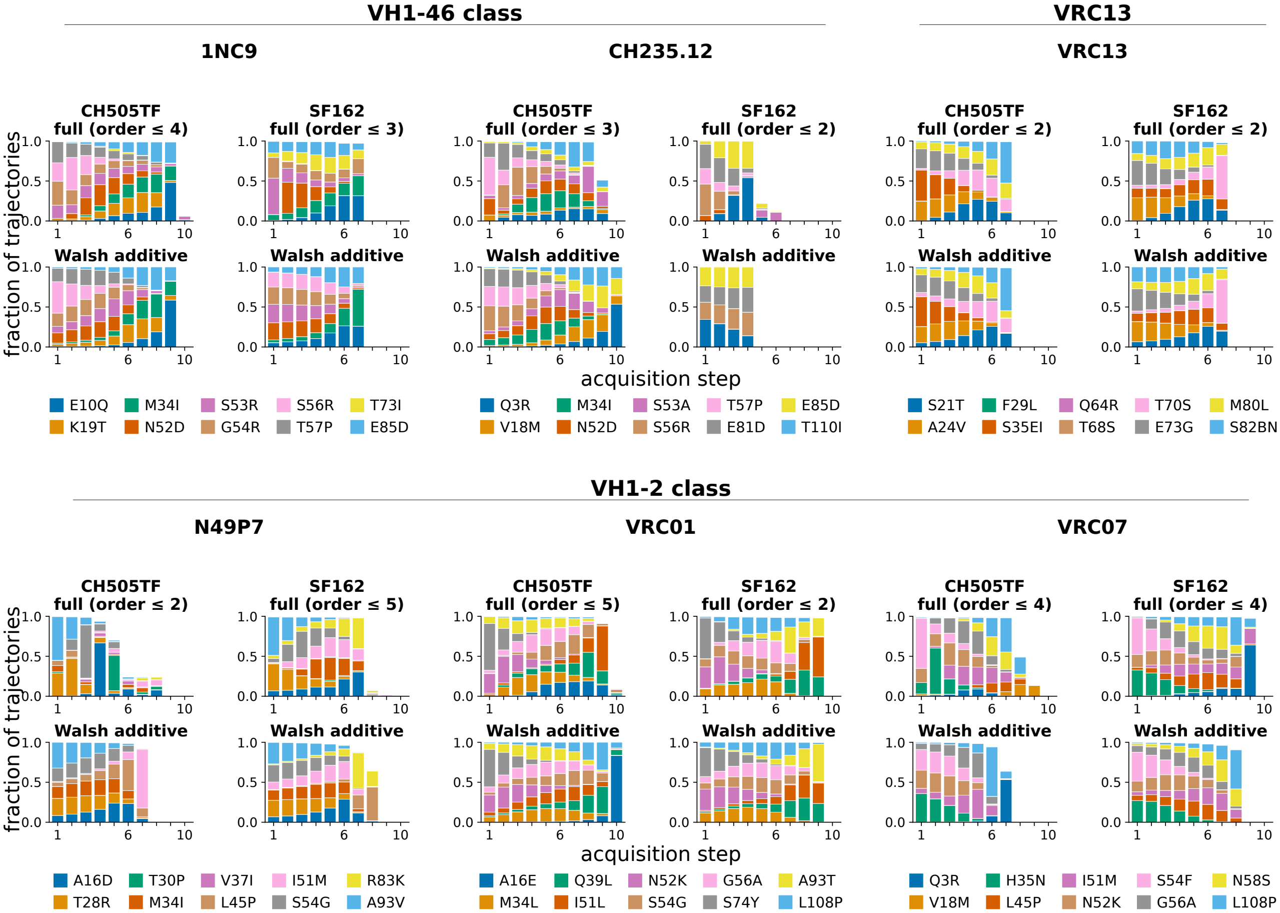


**Fig. S25. Simulated antibody maturation on full and background-averaged additive affinity landscapes.** Mutation acquisition for six antibodies under selection for binding to CH505TF or SF162. For each antibody–antigen pair, the upper row shows the full fitted landscape and the lower row shows its first-order Walsh–Hadamard approximation. In the additive approximation, each mutation has a fixed effect equal to its mean effect across all $2^9$ backgrounds at the other nine sites. Walks began at germline and acquired one mutation per step according to its relative fixation probability ($N = 1{,}000$, $\gamma = 0.5$). Bar height gives the fraction of 50,000 walks that completed the indicated step without a decrease in affinity. Colored segments identify the mutation acquired at that step.

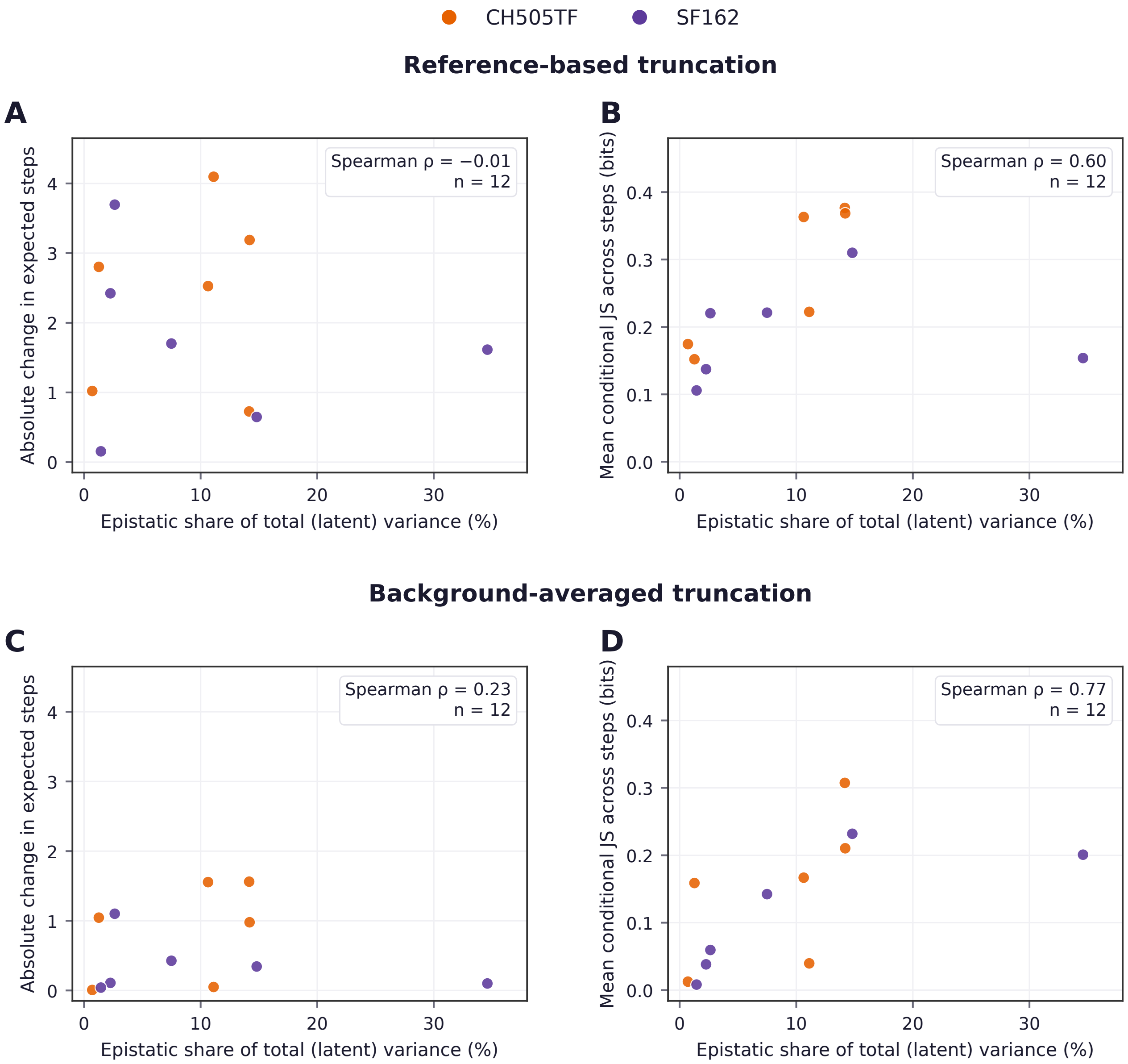


**Fig. S26. Relationship between the epistatic share of total latent binding-affinity variance and simulated maturation trajectories.** Each point represents one antibody–antigen complex ($n = 12$ per panel). Full and additive landscapes were compared using reference-based truncation (A, B) or background-averaged Walsh truncation (C, D). Panels A and C show the absolute difference in the expected number of steps completed before the first affinity decrease. Insets report Spearman’s $\rho$. Panels B and D show the Jensen–Shannon divergence between mutation-identity distributions conditional on completing each step without an affinity decrease, averaged equally over steps retained with positive probability in both models.

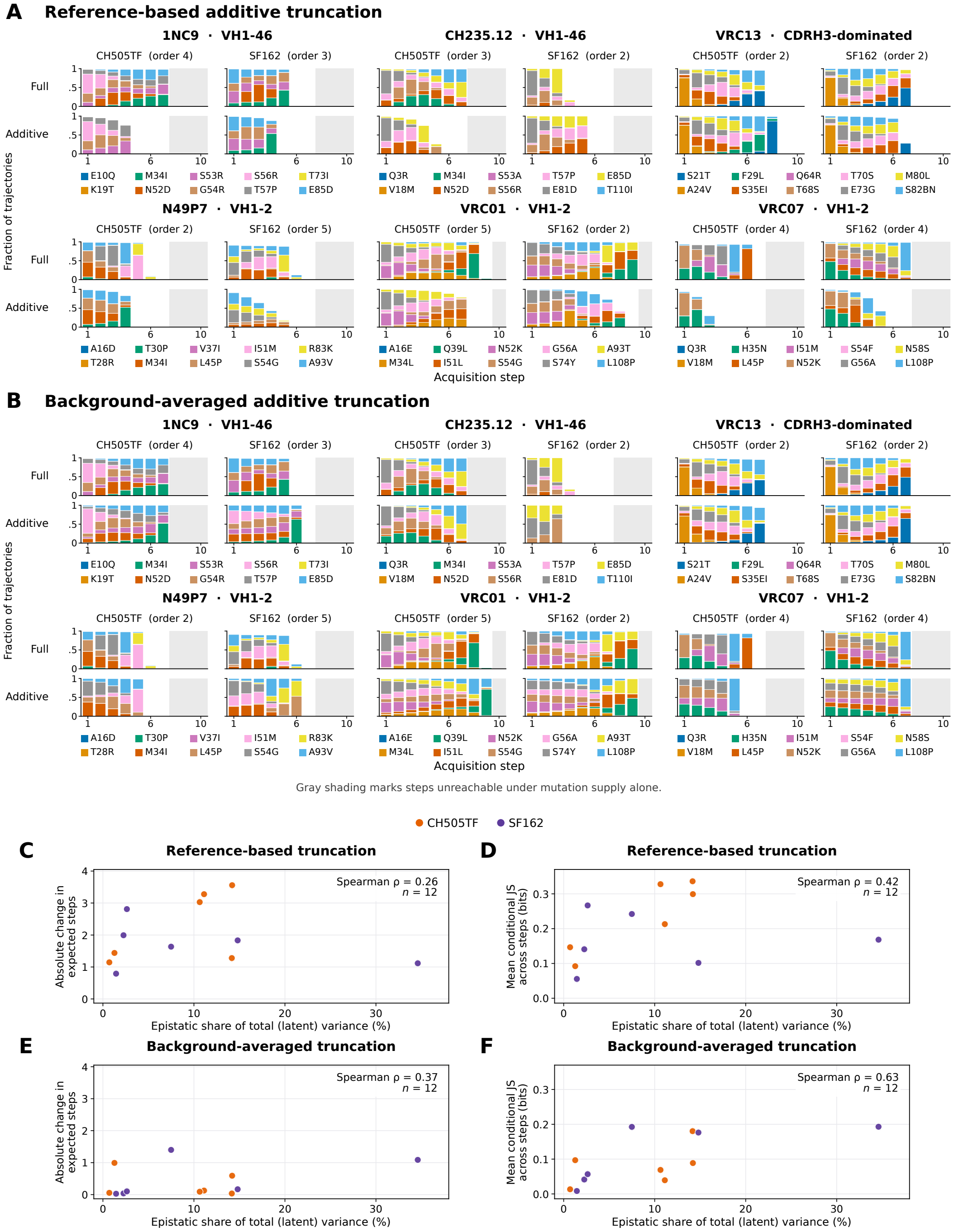



**Fig. S27. Antibody maturation trajectories with sequence-dependent somatic mutation rates.** (A, B) Mutation acquisition under the full binding-affinity landscape and its additive truncation, using sequence-dependent somatic mutation rates. The additive landscape retains first-order terms about the all-ancestral reference genotype in (A) and first-order Walsh coefficients averaged uniformly over all $2^{10}$ genotypes in (B). Full-model trajectories are identical in the two panels. Each colored segment gives the fraction of all starting trajectories that acquire the indicated substitution at that step without any decrease in affinity through that step. Gray shading marks steps unreachable under mutation supply alone. Antigen labels give the highest interaction order in each full model. (C–F) Each point represents one antibody–antigen landscape ($n = 12$; six antibodies, two antigens). The horizontal axis gives the percentage of total latent variance attributable to interactions of order two or higher, including residual variance in the denominator. For the reference-based (C, D) and background-averaged (E, F) truncations, we show the absolute difference in the expected number of retained steps (C, E) and the mean Jensen–Shannon divergence between distributions of the next acquired substitution (D, F). At each step, mutation-choice probabilities are conditional on retention through that step under the respective model. The mean weights equally all steps with positive retained probability in both models. Spearman's $\rho$ is calculated across the 12 landscapes in each panel.

**Table S1.** Spearman rank correlations between censored regression model coefficient magnitude and structural distance, by antibody and antigen, for Figure S5. $\rho$ is computed within each antigen. $q$ are Benjamini–Hochberg FDR-corrected $p$-values, with correction applied separately within each term type across all five antibodies and both antigens ($m = 10$). No correlation reaches $q < 0.05$.

| Antibody | Antigen | $n$ | $\rho$ | $p$ | $q$ |
|---|---|---|---|---|---|
| First-order (Minimum atom-to-atom distance to antigen) | | | | | |
| CH235.12 | SF162 (□) | 10 | -0.745 | 0.013 | 0.133 |
| CH235.12 | CH505TF (△) | 10 | -0.139 | 0.701 | 0.726 |
| VRC13 | SF162 (□) | 10 | -0.127 | 0.726 | 0.726 |
| VRC13 | CH505TF (△) | 10 | -0.297 | 0.405 | 0.675 |
| VRC01 | SF162 (□) | 10 | -0.382 | 0.276 | 0.675 |
| VRC01 | CH505TF (△) | 10 | -0.612 | 0.060 | 0.200 |
| VRC07 | SF162 (□) | 10 | -0.333 | 0.347 | 0.675 |
| VRC07 | CH505TF (△) | 10 | -0.624 | 0.054 | 0.200 |
| N49P7 | SF162 (□) | 10 | 0.164 | 0.651 | 0.726 |
| N49P7 | CH505TF (△) | 10 | -0.236 | 0.511 | 0.726 |
| Pairwise (Inter-residue C$\alpha$–C$\alpha$ distance) | | | | | |
| CH235.12 | SF162 (□) | 45 | -0.358 | 0.016 | 0.069 |
| CH235.12 | CH505TF (△) | 45 | -0.345 | 0.020 | 0.069 |
| VRC13 | SF162 (□) | 45 | -0.054 | 0.725 | 0.848 |
| VRC13 | CH505TF (△) | 45 | -0.218 | 0.151 | 0.251 |
| VRC01 | SF162 (□) | 45 | -0.336 | 0.024 | 0.069 |
| VRC01 | CH505TF (△) | 45 | -0.029 | 0.848 | 0.848 |
| VRC07 | SF162 (□) | 45 | -0.041 | 0.788 | 0.848 |
| VRC07 | CH505TF (△) | 45 | -0.329 | 0.028 | 0.069 |
| N49P7 | SF162 (□) | 45 | -0.130 | 0.396 | 0.565 |
| N49P7 | CH505TF (△) | 45 | -0.244 | 0.106 | 0.212 |
